# The noncoding evolution of mammalian cancer

**DOI:** 10.64898/2026.12.07.771978

**Authors:** Giada Padovani, Leslie A. Smith, Nathan P. Gilman, Geesa V. Daluwatumulle, Bria S. Smith, James A. Cahill, Kiley Graim

**Affiliations:** Engineering School of Sustainable Infrastructure and Environment, University of Florida; Gainesville, FL 32611, USA; Department of Computer and Information Science and Engineering, University of Florida; Gainesville, FL 32611, USA; UF Health Cancer Center, University of Florida; Gainesville, FL 32611, USA

## Abstract

Gene regulatory differences between model organisms and humans are a major barrier preventing pre-clinical discoveries from becoming human treatments. Analyzing the evolutionary history of gene regulatory elements across many species can guide model organism selection. We calculated genome-wide evolutionary scores across 241 mammalian species and trained a machine learning model on these data to predict cancer prevalence in 121 diverse species to discover mechanisms of cancer prevention and identify robust models of human cancers. Our model identified 116 cis-regulatory elements, most of which had not previously been linked to cancer. We found that human/animal similarity varies by cancer type and that cats are under-utilized models of cancer. These results suggest that regulatory evolution can guide animal model selection and identify therapeutic candidates.

## Introduction

Cancer is a genetic disease caused by mutations that promote uncontrolled cell growth and division. Uncontrolled growth leads cancer cells to outcompete healthy cells, ultimately leading to organismal death (*1–5*). Scientific knowledge of cancer development is largely based on the study of animal models, predominately mice (*6*, *7*), dogs (*8–10*), and rats (*7*). The degree to which these models replicate humans varies among species and cancer types, however, and scientific discoveries in animal models often do not translate to effective patient treatments (*11*, *12*). Only approximately 0.1% of drug candidates from preclinical research are eventually approved in human use (*11*), representing a monumental gap between research and clinical applications.

Spontaneous cancers in non-human mammals arise through the same processes as human cancers, making these species ideal natural models that complement engineered mouse models. Dogs are an excellent case study for the utility of comparative oncology. Despite a greater evolutionary distance, dogs and humans have greater cis-regulatory similarity than mice and humans (*13–15*). Pancancer analyses of dog tumors identified strong parallels between human and dog tumor RNA (*8*, *9*) and DNA (*17*, *18*), and dog super enhancers have greater sequence conservation with humans than with mice (*10*, *16*). Among placental lineages, 10-22% percent of transcription factor binding events are conserved (*15*, *17*), suggesting potential for extending analysis to additional species. This raises the question of which other readily accessible species are ideal models of specific human cancer.

Cancer incidence and mortality vary significantly among taxa. Analysis of necropsy data from 292 species demonstrated that neoplasia and malignancy rates differ by orders of magnitude across lineages (*18*), with mammals having a higher prevalence (median neoplasia prevalence 12%, median malignancy prevalence 7%), while amphibians and sauropsids had much lower prevalence (median neoplasia prevalence 1.2%–4%, median malignancy prevalence 0%–1.6%). Even within Mammalia, there is wide variation in cancer mortality risk, ranging from less than 2% (common porpoise) to rates greater than 60% (ferrets) (*18*); Carnivora has the highest risk amongst mammals (*18*), while Artiodactyla is the least cancer prone (*19*). These differences in cancer incidence rates suggest that species have evolved mechanisms that either lower or increase susceptibility to cancer.

The specific mechanisms underlying species’ variation in cancer incidence remain incompletely understood. Physiological characteristics such as body size, lifespan, and metabolic rate are insufficient to explain variations in cancer incidence (*19–21*). This is due, in part, to the evolution of genetic resistance mechanisms in many species (*23*). Analysis of 63 mammalian species showed that species with low cancer rates, such as the naked mole rat, have a higher number of tumor suppressor paralogs (*20*). Elephants have at least 20 copies of TP53, showing that in response to DNA damage, elephant cells had an increased apoptotic response compared to humans (*22*). Immune genes also play a role; In mammals, expansion of the MHC genes family is associated with lower mortality risk (*3*). For example, low variation in the MHC family in Tasmanian devils makes them more susceptible to transmissible cancer cells silencing MHC expression, which allows the tumor to be transmitted without being blocked by the host immune response (*3*, *19*, *24*). Additionally, noncoding DNA variations can cause dysregulation of regulatory sequences, resulting in altered gene expression in cancer (*25*).

Given this molecular complexity, it is advantageous to move from studies of individual species to a systemic many-species genetic approach to learn the mechanisms of cancer resistance. Comparative genomic resources are critical for this and rapidly expanding, notably the 241 mammalian species with aligned whole genome assemblies in the Zoonomia project (*26*). The Zoonomia alignment makes it possible to, for the first time, quantify evolutionary constraints on genomic regions, including cis-regulatory elements (CREs). CREs, such as promoters and enhancers, control when, where, and how strongly genes are expressed. Noncoding changes in CREs can alter the activity of cancer genes without changing the protein. Functionally important CREs evolve more slowly than neutral sequence, thus comparing CREs across species shows where CRE regulation of cancer genes has been conserved or has changed (*26*, *30*). Shared changes in evolutionary constraint are associated with shared phenotypic outcomes (*32–34*). phyloP tests whether the substitution rate in a region departs from the neutral expectation, identifying conservation (slower) or acceleration (faster) (*31*). Predictive models are frequently deployed to identify genomic signatures of cancer susceptibility and to predict phenotypes across individuals and species (*8*, *9*, *25*, *27*, *28*). Given the high failure rates in translational medicine due to the knowledge gap between model studies and human disease, better characterization of which organisms most closely model specific diseases may enable higher success rates in both basic science and pre-clinical medical research.

Towards this end, we quantitatively compare 240 mammalian species to human based on similarities in noncoding genomic conservation in cancer-related genes, to inform model organism selection for preclinical and basic science research. In parallel, we developed a machine learning model that predicts species-specific cancer susceptibility from noncoding genomic conservation and acceleration across hundreds of species. This model identified 116 CREs associated with differences in cancer prevalence across mammalian species. We use results from this to determine which species exhibit the most human-like evolutionary constraint at loci critical to cancer. Given the overall non-human-like evolutionary landscape of the most common model species and the existence of both more and less tractable potential model species, the genome-wide comparisons of evolutionary variations provided here help inform selection of optimal model organisms for preclinical studies. To facilitate this, we provide an interactive website to show CRE parallels across species. Results presented here highlight the under-utilized benefits of Carnivoran species in preclinical studies, including the jaguar and tiger which rank highest for several cancer types and point to domestic cats as an accessible comparator, and identify potential new molecular targets for cancer prevention.

## Results

### CRE conservation and acceleration across human and 240 mammalian species

We computed phyloP conservation and acceleration scores across 808,537 proximate and distal CREs identified by ENCODE for the 240 mammalian species present in the Zoonomia alignment at each human CRE ortholog. Of these, 108,534 regions are associated with at least one COSMIC cancer gene. We built an interactive website, https://graimlab.github.io/PanmammalianWebpage/, which provides an easy-to-use interface where users can evaluate conservation/acceleration across the Zoonomia mammals to find species with high correlation to human in user-provided gene sets.

To identify loci with shared patterns of selective pressure across lineages, we scanned significantly conserved regions associated with COSMIC cancer genes to determine which species shared conservation at each locus. CRE EH38E1864089, a regulatory element near BRCA1 on chromosome 17 (Figure 1), represents a good example. EH38E1864089 is significantly conserved in only six of the 240 species: five Primates (*Homo sapiens, Pan paniscus, Pan troglodytes, Gorilla gorilla, Pongo abelii*) and the Eurasian shrew (*Sorex araneus*), which belongs to the order of Eulipotyphlans. This example shows that patterns of CREs conservation can suggest candidate species for the study of specific cancer type regulation.

**Figure 1.**
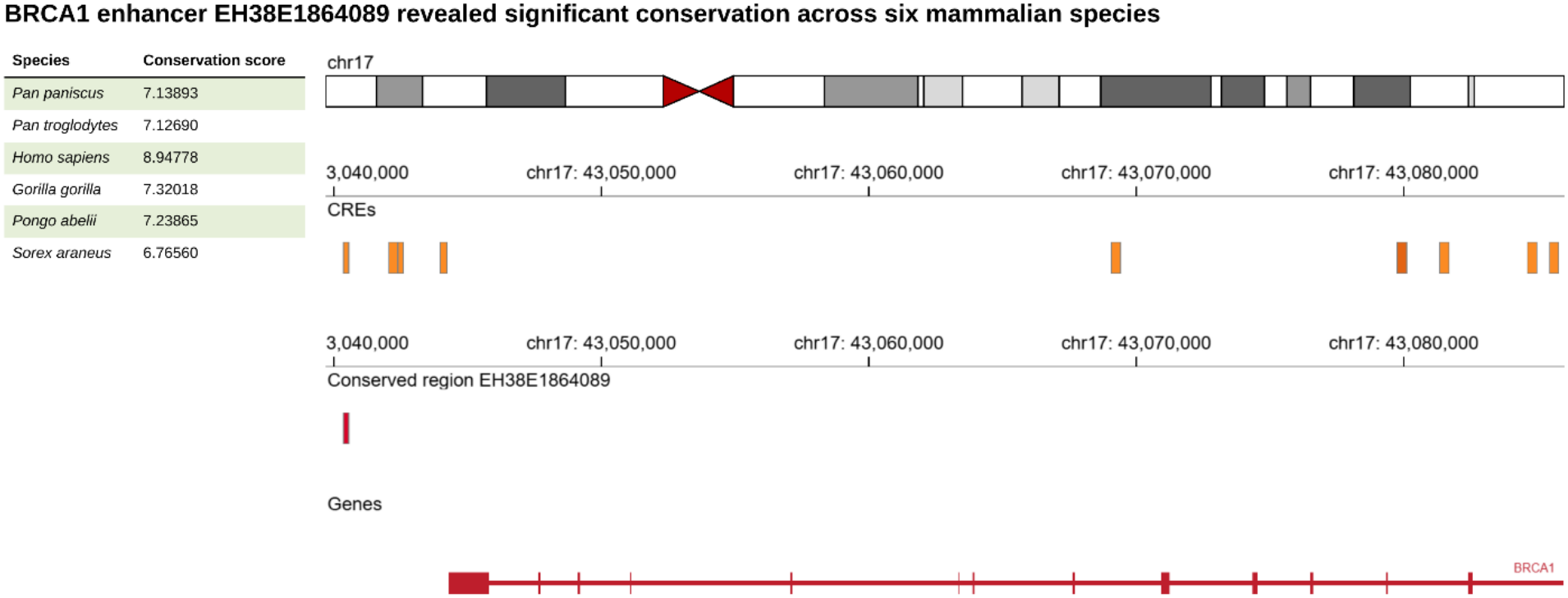
BRCA1 enhancer revealed significant conservation across six mammalian species. CRE EH38E1864089 is a conserved enhancer near BRCA1, showing significant sequence conservation (FDR < 0.05; phyloP conservation scores in the table) in only six species: five primates and one member of the order Eulipotyphla, the common shrew. CREs are colored by ENCODE class: distal enhancer-like (light orange) and proximal enhancer-like (dark orange). The conserved CRE is shown in red.

### Cancer-type specific correlation between mammals and humans

Spearman correlation analysis across genomic regions associated with each human cancer type showed that the patterns of conservation and acceleration between humans and other mammals in regions involved in the regulatory activity varies by taxonomic order. Broadly, cancer types with the highest correlation between non-primate mammals and humans are mesothelioma, kidney, urothelial and soft tissue sarcoma, while the ones that are less correlated are testicular and rare tumor types (Figure 3A).

Species belonging to the orders of Chiroptera and Eulipotyphla are consistently at the low end of the distribution (Figure 3B), whereas species belonging to Rodentia and Carnivora were consistently found among the more correlated species across most cancer types. Although Rodentia species tend to score highly, mouse (*Mus musculus*) has a significantly lower correlation to humans than expected by chance (0.28 in permutation test, p = 0.0033) across all cancer types, indicating that the mouse is on average less human-like than a randomly selected mammalian species. This disparity is particularly evident for two cancers of the male reproductive system (testicular and prostate), pancreatic cancer, and other rare tumor types (Figure 3B).

Among carnivorans, the dog ranked first of the 194 species for both thyroid cancer (rho = 0.29) and hepatocellular cancer (rho = 0.25). In contrast, the jaguar (*Panthera onca*) is the highest human correlated species for several gastrointestinal cancer types (colorectal, intestine, esophagus) and lung cancer, and the tiger (*Panthera tigris*) ranks highest for gastric cancer (rho = 0.22; Figure 3D). Jaguar was also significantly more correlated than average to human across all cancer types (0.77, in permutation test, p = 0.0006). The whole family ranked high at these regions: all 7 felids placed in the top 10 for esophageal cancer, 6 of 7 for lung cancer, 5 for intestinal cancer and 4 for gastric cancer. No felid reached the top 10 for small intestine, colon, liver or pancreatic cancer, and the dog ranked first for hepatocellular cancer, a cancer where only the jaguar (8th) of the felids reached the top 10 (Figure 3D).

Another example is soft tissue sarcoma, for which dogs have been extensively used as models. Sarcomas are a group of tumors with mesenchymal origin (*47*, *48*), rare in human adults but more common in dogs, where they represent 1-15% of malignant tumors compared to less than 1% in humans (*8*, *49*). Despite their use as model species for this cancer type, the ranked Spearman correlation for soft tissue sarcoma shows dogs at a lower rank than many Rodents (0.17), including mouse (0.22). The highest correlation (0.44) was observed in the hazel dormouse (*Muscardinus avellanarius*; Figure 3C).

### A regression model of species cancer prevalence

Of the 240 mammalian species from Zoonomia (*26*), 37 matched Compton et al’s (*18*) malignancy prevalence dataset. Extending the malignancy prevalence value to the family level for each of the 37 exact matches expanded our training dataset to 121 species (Figure 2). Across the 7 models constructed (Table 1; see Methods), cross-validated RMSE ranged from 0.060-0.072. Models 1, 2, 5 and 6 performed within one standard error of each other, and Model6 reached this accuracy from 31,395 candidate regions instead of 549,168 regions. The Model6 cross-validated RMSE was 0.066, compared with 0.094 for the intercept-only model (a 30% reduction). Figure 4A shows fitted prevalence for the training species under Model6 and under a model trained on the 37 exact-match species. The Model6 signature included 116 CREs with nonzero coefficients, 9 of which are associated with COSMIC cancer genes (Table 2; all 116 regions in Table S1). The genes assigned to the 116 regions were not enriched for any pathway or function in g:Profiler (all genes, COSMIC genes, MSK-IMPACT genes).

**Figure 2:**
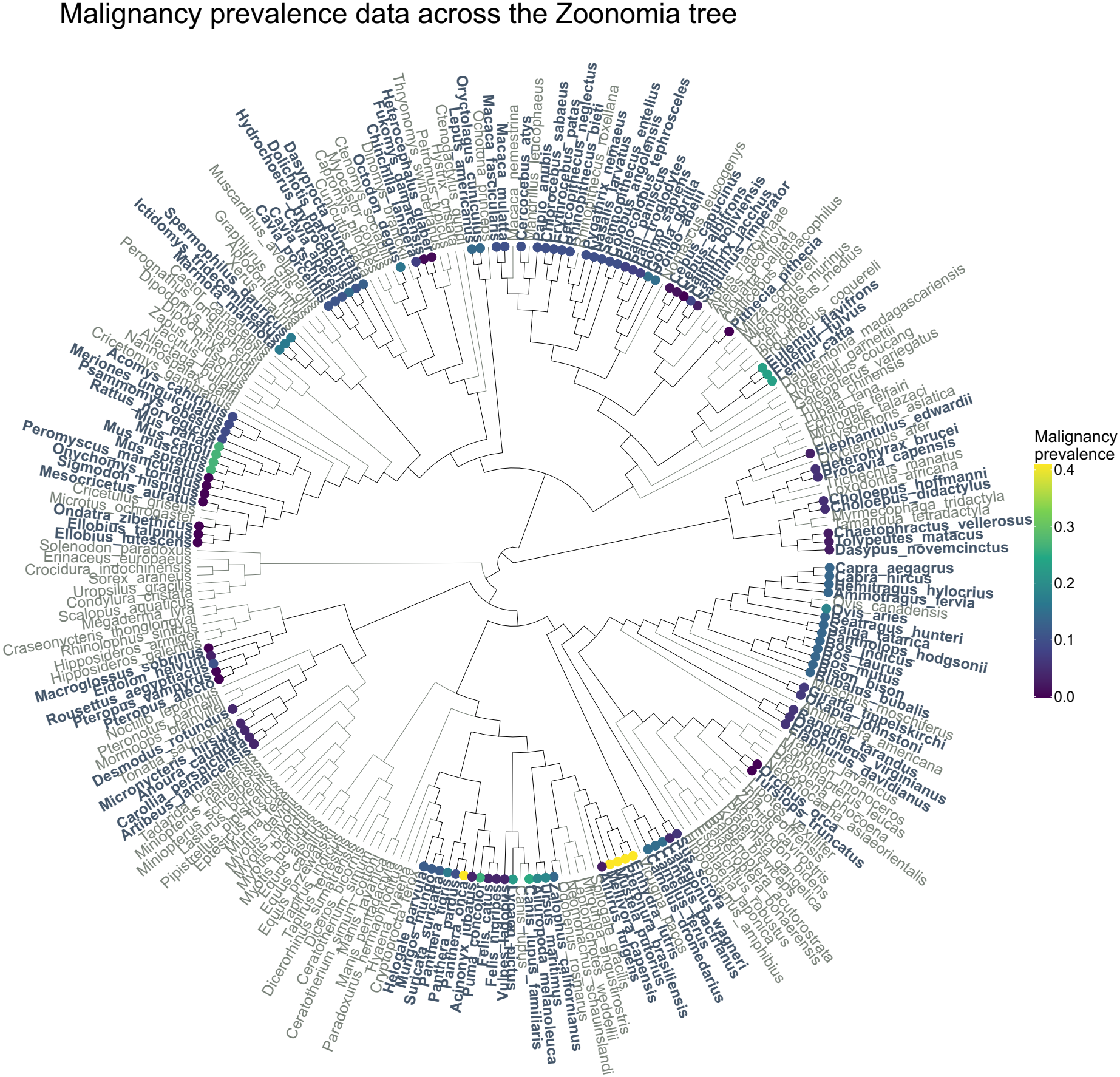
Malignancy prevalence data across the Zoonomia tree. Phylogenetic tree of 240 mammalian species. Species for which malignancy prevalence data were available (Compton et al 2025) are labeled in blue. Dot color shade at each branch scale with malignancy prevalence.

**Figure 3:**
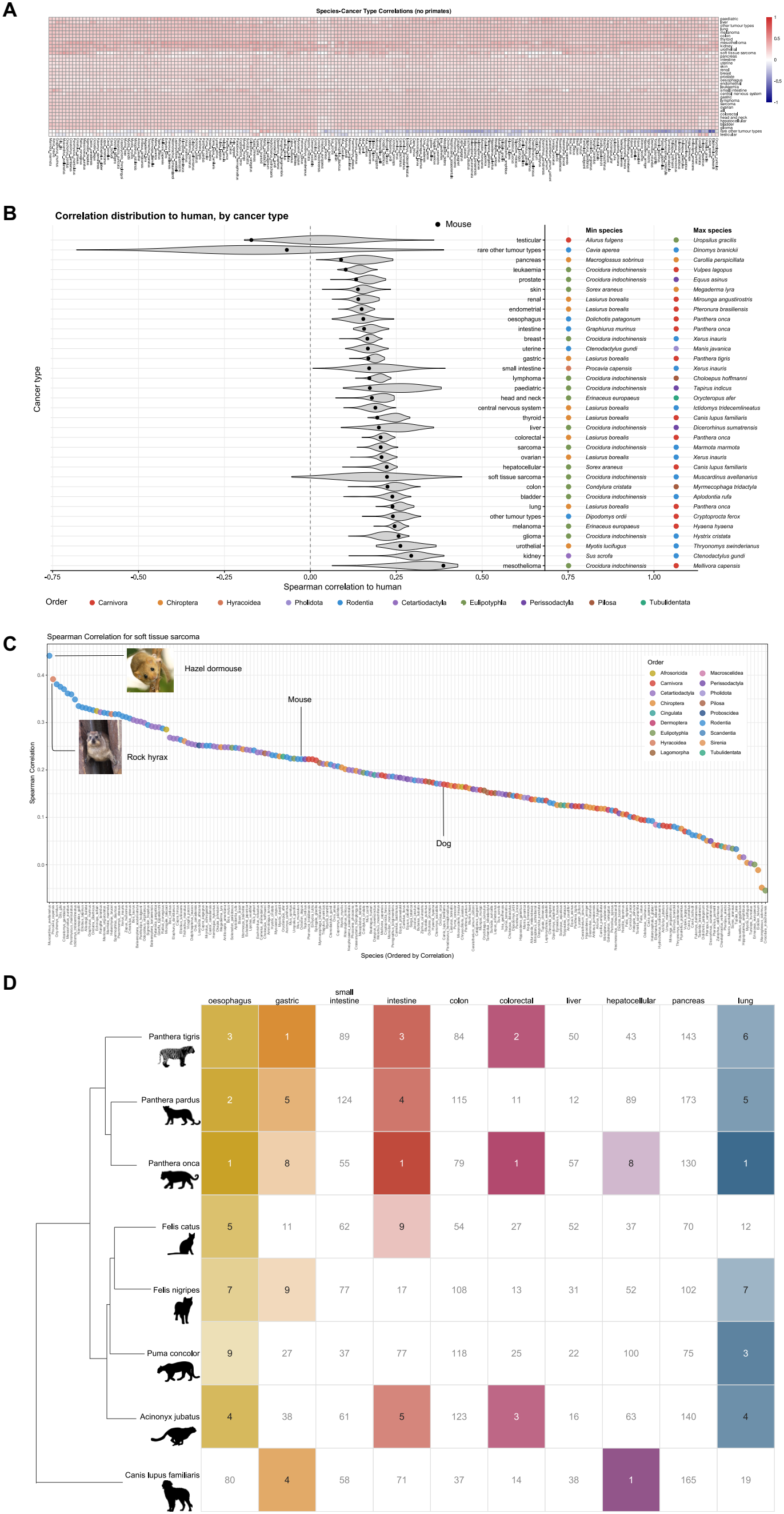
Cancer-specific CRE correlations across species. **(A)** Heatmap of pairwise Spearman correlations between non-primate species and human across cancer types. **(B)** Violin plot of all species Spearman correlation to human at the regulatory regions near COSMIC genes of each cancer type. Species names correspond to the most correlated with human (Max species - right end) and the least correlated (Min species - left end) for each cancer type. Each species name is marked with a dot colored according to its taxonomic order. Black dots represent mouse correlation to human. **(C)** Spearman correlation to human for soft tissue sarcoma, ranked by correlation and colored by order. **(D)** Rank of each felid species by Spearman correlation to human (1 = most human-like). The domestic dog as outgroup, and member of the order of Carnivora most widely used as a cancer model. Species are arranged by their phylogeny (left). Colored cells mark ranks in the top 10, with a different hue for each cancer type and darker shades for higher ranks; gray numbers mark ranks outside the top 10. Silhouettes: PhyloPic.com

**Figure 4:**
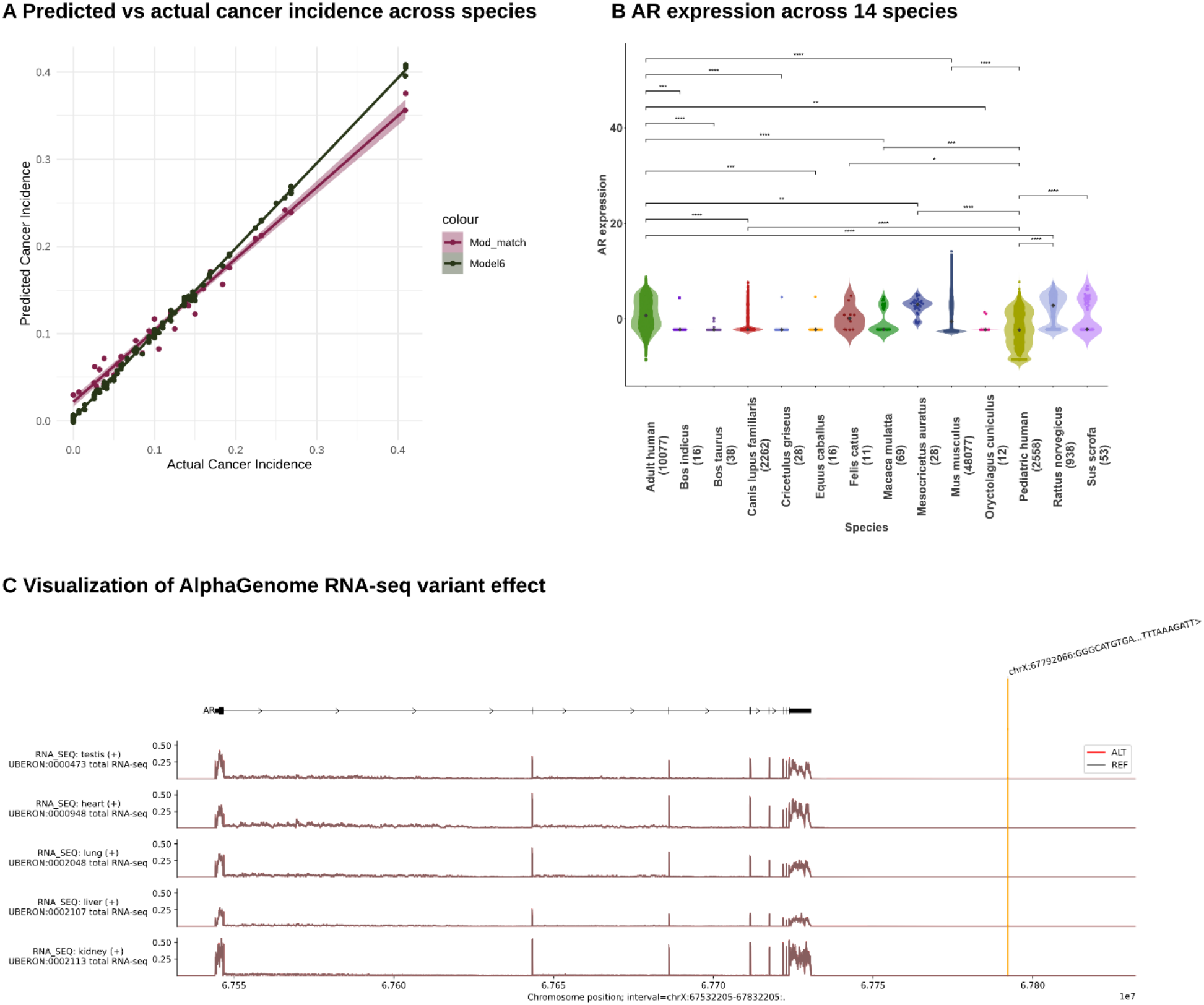
A computational model of cancer incidence across species. **(A)** Predicted vs actual cancer incidence across species. Mod_match (magenta) includes only exact matches between species with known cancer incidence and species in the Zoonomia dataset, while Model6 (dark green) extends the species pool assigning to each species without direct data the incidence value of its nearest phylogenetic match, until reaching the family level. **(B)** Violin plots showing AR gene expression in 12 non-human mammalian species with at least 10 tumor samples and human (adult and pediatric). Brackets show two-sided Mann-Whitney test between human and non-human groups, with Benjamini-Hochberg adjustment over all 24 comparisons (Table S7). **(C)** Visualization of AlphaGenome RNA-seq variant effect prediction of deleted regulatory region for AR gene (hub node in HumanBase network above, involved in prostate cancer), evaluated in tissues of interest. Yellow line indicates location of 280bp deleted regulatory region.

**Table 1:**
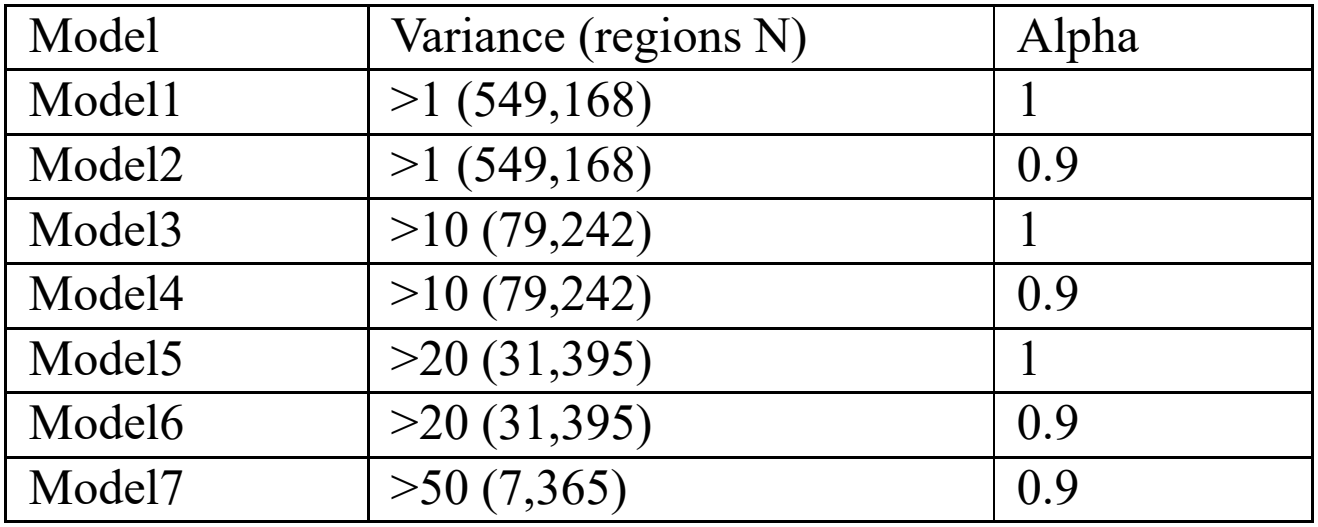
Parameters for the seven elastic net models trained on the phyloP scores to identify genomic loci associated with species-level cancer incidence rates.

| Model | Variance (regions N) | Alpha |
|---|---|---|
| Model1 | >1 (549,168) | 1 |
| Model2 | >1 (549,168) | 0.9 |
| Model3 | >10 (79,242) | 1 |
| Model4 | >10 (79,242) | 0.9 |
| Model5 | >20 (31,395) | 1 |
| Model6 | >20 (31,395) | 0.9 |
| Model7 | >50 (7,365) | 0.9 |

**Table 2:** Model6 nonzero features associated with COSMIC cancer genes.

| **Name** | **Cancer type** | **Cosmic gene** | **Region upstream gene** | **Region downstream gene** |
|---|---|---|---|---|
| EH38E1459681 | CCRCC, melanoma | ZEB1 | ZNF438 | ZEB1 |
| EH38E1479072 | AML, leiomyoma | KAT6B | ADK | KAT6B |
| EH38E1505903 | gastric, NSCLC, endometrial | FGFR2 | FGFR2 | ATE1 |
| EH38E1409866 | T-ALL | PTPRC | PTPRC | NR5A2 |
| EH38E1871878 | ALL | HLF | HLF | MMD |
| EH38E2107138 | MDS, CMML | ASXL1 | ASXL1 | NOL4L |
| EH38E2059476 | lipoblastoma | COL3A1 | GULP1 | COL3A1 |
| EH38E2026046 | follicular thyroid | PAX8 | PAX8 | CBWD2 |
| EH38E2756962 | prostate | AR | AR | OPHN1 |

Cancer prevalence did not differ among measured (n=37), imputed (n=84), and predicted (n=119) values (Holm-adjusted Mann-Whitney p = 0.42–0.63; Figure S1, Table S4; per-species values in Figure S6), showing predictions did not shift from training values. None of the three distributions were normal (Shapiro-Wilk p = 0.001, 2.7×10⁻⁷ and 1.3×10⁻⁴ for the measured, imputed, and predicted groups; Figure S2) and so we used rank-based tests and Spearman correlation. Among the 194 non-Euarchontan species, Spearman correlation to human at the 116 regions ranged from −0.14 to 0.28 and was highest in the hippopotamus (rho = 0.28; 95% CI 0.10–0.44), followed by the Ganges river dolphin (rho = 0.18; 0.0006–0.34) and giant panda (rho = 0.17; −0.0001–0.35). Dog and mouse ranked lower (rho = 0.09 and 0.06) (Figure 5A). Across 1,000 resamples of the 116 regions, the hippopotamus had a median rank of 3 and was in the top 10 in 75% of resamples, compared with 30% for the dolphin and 32% for the panda (Table S3). Correlation to human was not significantly associated with adult body mass (rho = 0.13, p = 0.09, n = 166; Figure S3).

**Figure 5:**
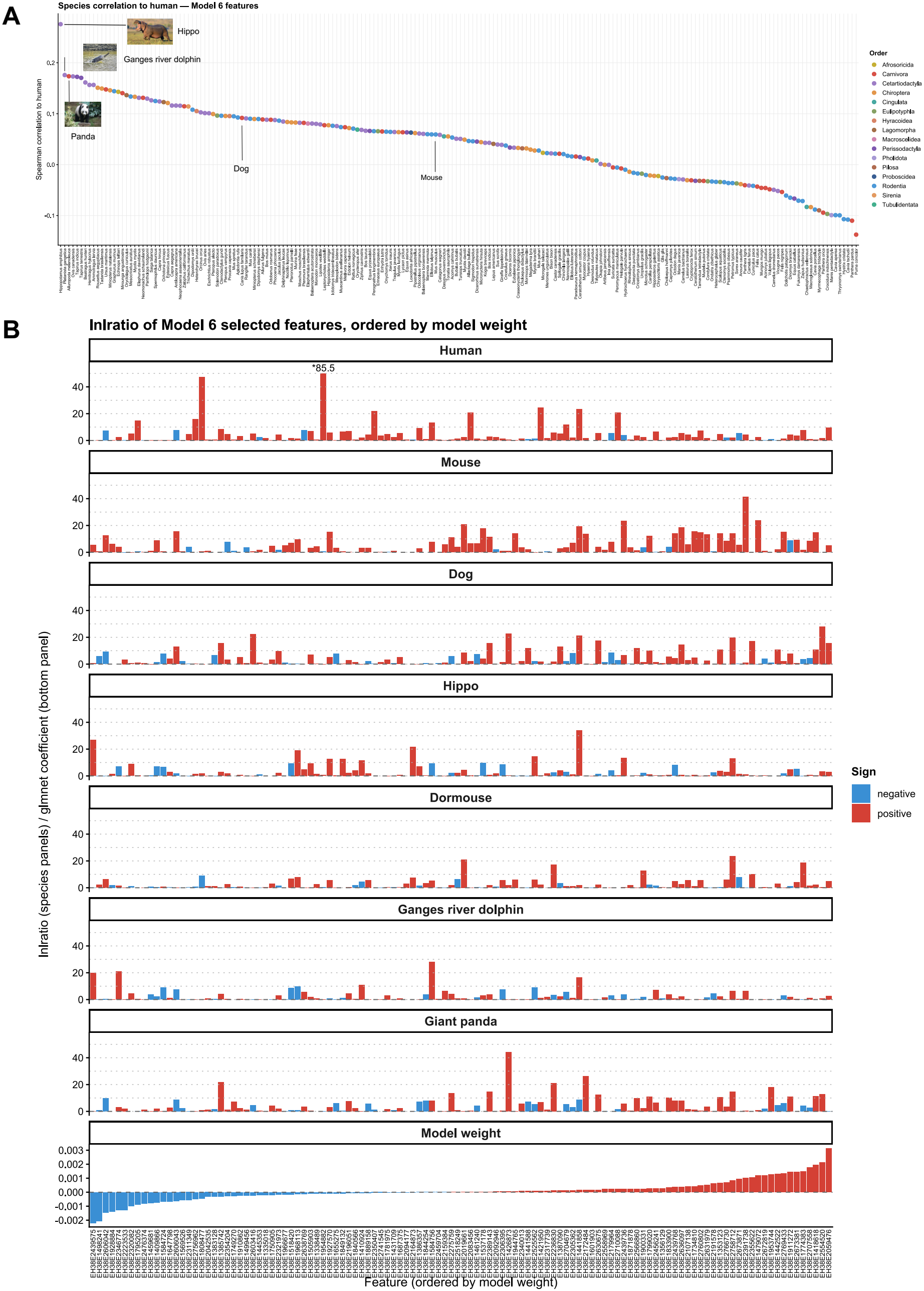
CREs that predict cancer resistance or susceptibility across species. **(A)** Ranked Spearman correlation to human of the 116 features (CREs) selected by Model6. Species are colored by taxonomic Order. Excludes primates, tree shrews, and flying lemur. **(B)** phyloP lnlratio at the 116 Model6 regions in seven representative species. Panels 1–7 show human, mouse and dog (the main model organisms), hippopotamus (highest correlation with human at these regions), hazel dormouse (highest correlation with human in soft tissue sarcoma), Ganges river dolphin and giant panda. Within every panel, regions are ordered by Model6 weight and each bar is the lnlratio of one region. Bar colour gives the direction of selection from the sign of the phyloP p-value: red, conservation; blue, acceleration. Bars are truncated at 50; an asterisk marks a truncated bar and the number above it gives its true value (human, EH38E1954882, 85.5). The bottom panel shows the Model6 weight (elastic-net coefficient) of each region, in the same order as in the panels above.

Figure 5B shows the 116 selected features, ordered by model weight, in 7 representative species: the main model organisms (human, mouse, dog), hippo (highest correlation with human), hazel dormouse, Ganges river dolphin, giant panda (values for all 116 regions in Table S2). Most of the features are conserved regions (positive pvalue on lnlratio – red color) in all species, with some peaks in human. The human region that shows as most conserved (EH38E1954882, lnlratio = 85.5) is not significantly conserved in the other six species (Figures S4 and S5 plot human against dog and hippo at all 116 regions). EH38E2391738, near FAM172A, has the highest lnlratio (41.4) in mouse and shows significant acceleration in the Ganges river dolphin (lnlratio = 6.58, FDR = 0.014). Three regions are significantly accelerated in human: EH38E2638769 (near PRDM14), EH38E2606043 and EH38E2606042 (both near ERICH1). EH38E2638769 is not significant in mouse, dog, dormouse or panda, but is significantly conserved in hippo (lnlratio = 4.99, FDR = 0.043) and Ganges river dolphin (5.61, FDR = 0.031). Both the other two regions are strongly conserved in mouse (EH38E2606043: lnlratio = 15.44, FDR = 0.00028; EH38E2606042: lnlratio = 12.39, FDR = 0.005), as is dog at EH38E2606043 (lnlratio = 13.02, FDR < 0.001), whereas the dormouse is significantly conserved at EH38E2606042 (FDR = 0.031) and hippo shows no significant signal at either. Panda is significantly accelerated at both (EH38E2606043: lnlratio = 8.68, FDR = 0.004; EH38E2606042: 9.87, FDR = 0.002), the Ganges river dolphin at EH38E2606043 (7.75, FDR = 0.006) and dog at EH38E2606042 (9.27, FDR = 0.0008).

## Discussion

Here we presented an approach to address the role of noncoding regulatory regions in cancer evolution. We assessed acceleration and conservation of regulatory regions in 240 mammalian species, calculated their similarity to human at regions near COSMIC cancer genes for each cancer type and taxonomic order, and predicted cancer incidence across the phylogenetic tree. Coding sequence differences do not fully explain many mammalian phenotypes, including diseases, suggesting that much of the variation may be driven by differences in the regulatory network that controls gene expression (promoters and enhancers) (*30*, *50*). Comparative genomics applied to cancer brings together veterinary medicine, evolutionary biology, and oncology, and can reveal mechanisms and patterns underlying cancer susceptibility or resistance. The great variability in cancer risk across mammals provides an under-leveraged platform to investigate how evolution of regulatory regions relates to cancer.

Conservation at EH38E1864089 exemplifies of the benefits and motivation for this approach. EH38E1864089 is an enhancer close to BRCA1 (*52*), that shows significant conservation in 6 of the 240 species analyzed, 5 of which are primates and 1 is the common shrew (*Sorex araneus*). Similar conservation pattern among primates is expected for shared ancestry, but the common shrew may represent a good model organism to study the regulatory activity of BRCA1. This is the same logic our model and similarity analysis apply to find which regions are conserved or accelerated in each species and how those patterns relate to cancer incidence.

### The most common model organism is a below-average representation of human cancer

As the mouse is the most widely used model for human cancer, we asked if its regulatory landscape is closer to human than expected by chance. In the correlation analysis, mouse (*Mus musculus*) is significantly less correlated to human than expected by chance (0.28 in permutation test, p = 0.0033) across all cancer types, indicating that the mouse regulatory region conservation pattern is on average less human-like than a randomly selected mammalian species. Consistent with previous studies on prostate (*53*) and pancreatic cancers (*54*), mouse is at the lowest end of the correlation with human in prostate, testicular, pancreatic cancer, and other rare tumor types. Although for rare tumor types the result is limited by both the insufficiency of data on rare tumors and the variability between them. This suggests that for most tumor types, but specifically for the ones mentioned above, other mammals with more human-like regulatory conservation pattern may be better candidates.

### Rodentia and Carnivora are often strong models of cancer

Overall, species belonging to the orders of Rodentia and Carnivora were often found at the higher end of the correlation. Mouse is the most commonly used rodent model for many practical reasons beyond having similar physiology to human, including the ease of maintaining them in laboratories and the availability of many inbred strains (*55*). The high correlation of other species in the rodent order suggest that these other rodent species may have similar practical advantages to the mouse, with the added benefit of having more human-like regulatory pattern.

Studies on cats and dogs, both belonging to carnivorans, show that these species also have a similar physiology to humans. Their practicality comes more from the high level of veterinary care that they receive (*56*), complementing the mouse model. Our data shows that dog ranks first at regions involved in thyroid cancer and hepatocellular cancer, and consistent with previous studies on hepatic biology and histomorphology patterns (*57*, *58*). Dogs have been used as models for sarcomas because sarcomas are more common in dogs than in humans (*8*, *49*), but for soft tissue sarcoma our analysis shows the correlation of dog was lower than many rodents, including mouse, and the highest correlation was in another rodent: the hazel dormouse (*Muscardinus avellanarius*). The amount of constraint detected in a species correlates with its average branch length to the closest species in the alignment, and differences in assembly contiguity and quality may contribute (*26*). Alignment coverage is also uneven and elements that evolve quickly align only to closely related species(*26*).

### Felidae are under-utilized models of cancer

Jaguars (*Panthera onca*) belong to Felidae, the same family as the domestic cat. In the order of Carnivora, Feliformia separated from Caniformia 50-55Ma (*59*) and the Panthera lineage diverged from the rest of Felidae around 10Ma (*60*). Therefore, jaguars are evolutionarily closer to domestic cats than to dogs. Domestic cats are already a studied subject in veterinary oncology (*61*, *62*), despite not being a model organism and being a secondary model compared to dogs. Given cats closer relatedness to jaguars, and being widely used as pets, they could be an accessible source of data for those cancer types for which jaguars show high correlation to human: esophageal, intestinal, colorectal and lung cancer. The same reasoning applies to tiger (*Panthera tigris*), which ranks highest for gastric cancer.

Most of these correlations involve the digestive tract, which suggests a dietary component since both species are hypercarnivores and a carnivorous diet increases the risk of colorectal cancer in humans. Instead, IARC classifies red meat as probably carcinogenic (group 2A) and processed meat as carcinogenic (group 1) (*63*). This indicates that the certain carcinogenic compounds are attributed to cooking and processing, which are absent from the diet of wild felids. It remains open whether eating red meat carries additional carcinogenic factor that have not yet been identified and they would influence obligate carnivores. Domestic cats in contrast, are usually fed heat-processed commercial foods. Such foods have tested positive for mutagenic activity due to carcinogenic compounds formed during food processing (*64*, *65*). We hypothesize that shared dietary exposure to carcinogenic compounds, together with the close relationship of domestic cats to the felids most similar to humans at these regions, makes domestic cats an informative comparator for the digestive cancers where wild felids rank high.

### Identifying novel candidate regulators of cancer risk across mammalian species

Evaluating CREs associated with differences in cancer incidence across mammals provides insights into potential therapeutic targets for preventing human cancers. We created machine learning models trained on conservation scores at regulatory regions with variance above 20 (31,395) in 121 species, using malignancy prevalence from the literature extended to species in the same genus or family (see Methods). We found that evolutionary signal at noncoding regions carries information about cancer prevalence that is absent from the mean prevalence alone. The optimal model, Model6, reaches this accuracy with only 116 regions carrying nonzero coefficients, so a small fraction of the regulatory landscape accounts for the predictive signal.

Model6 retained 116 regions with non-zero coefficients, 9 of which (8%) were assigned to COSMIC cancer genes (Table 2), compared with about 13% of all regions tested. Three of these genes, *AR* (prostate cancer; (*66*, *67*)), *ZEB1* (clear cell renal cell carcinoma and melanoma;(*68*, *69*)) and *COL3A1* (lipoblastoma, (*70*) and progression in gastric cancer and aggressiveness in esophageal squamous carcinoma (*71*, *72*)), fall in the same HumanBase functional network (*44*) (data not shown). The several other regions from Model6 are associated with genes with documented roles in tumor biology. For example, the region with the largest model weight is close to both the COSMIC gene COL3A1 and GULP1, which is silenced in ovarian cancer (*73*). The strongest predictor in Model6 therefore sits at a locus where two independent genes have documented roles in carcinogenesis. Other non-COSMIC genes with cancer associations include PTK2, a biomarker and therapeutic target in lung cancer (*74*), PFKP, a prognostic marker in breast cancer (*75*), and FOXC1, which regulates proliferation, stem-cell maintenance, migration and angiogenesis across carcinomas (*76*).

We excluded Euarchonta (non-human primates, tree shrews and flying lemurs) from the ranking. A high correlation is expected from shared ancestry and reflects phylogenetic proximity, not evolutionary conservation (*77*, *78*). Restricting the ranking to the remaining species identifies the ones that resemble humans at these regions despite their evolutionary distance. Across the 116 Model6 regions, in Spearman correlation to human among non Euarchontan species (Figure 5A), the hippo is the species most similar to humans at the regions that predict cancer prevalence. It ranks first among the 194 non-Euarchontan species and remains among the most similar when the regions are resampled (Figure. 5A). The Ganges river dolphin, a cetacean from the hippo’s sister lineage (*79*, *80*), ranks second. Neither is a conventional model for human cancer, yet at these regions the hippo is more similar to humans than the mouse or the dog. We therefore nominate the hippo as a candidate comparative model for the cancers these regions govern, with the Ganges river dolphin and the giant panda as further species to examine.

Malignancy prevalence comes from necropsies and veterinary records, which differ in sample size and in how likely a tumor is being detected. Species with fewer necropsies have noisy estimates, and a malignancy prevalence of 0 can reflect small samples more than real low prevalence. Prevalence also varies within species, and 84 of the 121 training species inherit prevalence from relatives in the same genus or family. In addition, the quality of each reference genome in terms of coverage and assembly contiguity affects its phyloP scores and adds noise that we cannot separate from the biological signal (*26*).

This study shows that noncoding evolution across mammals carries information about cancer. We quantify how species differ in conservation/acceleration of regulatory regions at cancer genes and how these resemble human regulatory patterns. This can be used to identify robust model organisms for specific phenotypes such as cancer. To facilitate this, we provide an interactive web portal that ranks model species’ similarities to human across a user-provided list of genes. Ranking of species by genomic variation can be used to nominate candidate species for future studies. We also build a machine learning model that predicts species-level cancer incidence using CREs conservation across 240 mammalian species. This model identified 116 regions associated with cancer susceptibility across species. The strongest signals come from genes already linked to cancer. These results can be taken forward in several directions, for example testing in functional assays, tissue specificity, or extending the analysis to additional species as data becomes available. Together, we provide two approaches for cancer biomarker discovery and for identifying robust species for basic science and preclinical studies that may reduce the failure rates when translating to human studies.

## Methods

### PHAST phyloP Computation

PHAST phyloP (*31*, *35*) was used to identify both conserved and accelerated regions of the genome across all 240 mammalian species as well as on each internal node of the 240 Zoonomia species alignment (*26*). PHAST phyloP was run on each mammal’s tree using the likelihood ratio test. PHAST phyloP calls were run on each mammal chromosome by chromosome using the Snakemake framework (version 9.4) (*36*). To assess the selection type across branches, we ran phyloP between each species and human. Each PHAST phyloP call was given 150gb and run on 1 cpu. All computation was done on HiperGator, UF’s supercomputer.

FDR was computed in R with the Benjamini-Hochberg procedure (*37*). The randomized chromosomes we used to compute FDR were made using the PHAST msa tool and run in phyloP identically to the real data. All regions were associated with the two closest (upstream and downstream) transcription starting sites (TSS) from GCF_000001405.39_GRCh38.p13_genomic.gene.pc.TSS.bed using bedtools (*38*), and then matched with ENCODE Cis Regulatory Elements (CREs) (*39*). Of the 808,560 ENCODE CREs, 23 were removed because of malformed characters and coordinates in the phyloP output, which left 808,537 regions. Distance from the TSS was calculated as the shortest genomic gap between the edge of the region and the closest edge of the TSS. We intersected with COSMIC (*40*) Cancer Genes Census v104 on GRCh38 (https://cancer.sanger.ac.uk/census). The full set of regions was used to generate the matrix used in the model, while the COSMIC subset was used for cancer type specific analyses.

### Spearman correlation of genomic conservation/acceleration

The full dataset of phyloP scores was then divided by cancer type, defined by COSMIC (*40*). We computed Spearman correlation between human conservation score and the conservation score of each species. Correlations were calculated both genome-wide and for specific cancer types. Input data consisted of phyloP conservation scores across species (rows) and genomic regions (columns). For each cancer type, species were ranked by Spearman correlation to human, and each species’ percentile rank (rank / 194; 1 = most human-like) was recorded. We summarized each species by its median percentile rank across the 34 cancer types. This was repeated B = 10,000 times (seed 1). The two-sided empirical p-value was calculated as (1 + k) / (B + 1), where k is the number of null medians at least as distant from 0.5 as the observed median.

### Linking genomic conservation and acceleration to cancer incidence rates

We linked the Zoonomia species tree with available cancer incidence data from (*18*)(Figure 2). Matching prioritized exact species matches, followed by species in the same genus and, if not present, species in the same family. When multiple candidate species existed at the same taxonomic level, phylogenetic distance was calculated using branch lengths from the Zoonomia phylogenetic tree, selecting the species with minimum distance. We then used elastic net regression through the glmnet package in R (*41*, *42*). After testing each alpha parameter between 0 and 1 with increments of 0.1, we selected optimal alpha values of 0.9 and 1.0 for final model construction based on cross-validation performance. We filtered ENCODE regions based on variance, applying four different variance cutoffs (>1, >10, >20, >50) to reduce noise and improve performance. We constructed seven models using different combinations shown in Table 1.

For each model we performed 10-fold cross-validation with cv.glmnet (seed 42) and report cross-validated error as RMSE at lambda.min. The variance filter was computed on the 121 training species without using prevalence values. Models were compared by RMSE and its standard error, and Model6 was selected because it matched the accuracy of the least restrictive models from the fewest candidate regions. As a reference we used the intercept-only model, the first model on the glmnet regularization path (all coefficients zero), evaluated on the same folds. We also trained a model on the 37 species with exact matches. Model6 was then used to predict prevalence for the 119 Zoonomia species without training values. Measured (n = 37), imputed (n = 84) and predicted (n = 119) values were compared with pairwise Mann–Whitney tests with Holm adjustment for the three comparisons, after Shapiro–Wilk tests showed that none of the three distributions was normal.

### Functional impacts in cancer incidence-associated noncoding elements

From Model6 we extracted non-zero coefficients representing the more important regions and performed functional enrichment analysis in gProfileR (*43*). Along with the full set of genes we tested for enrichment subsets of genes contained in COSMIC (COSMIC Cancer Genes Census v104)(*40*), The 9 COSMIC-associated genes were submitted to HumanBase (*44*) to find functional network enrichment, and we recorded which genes fell in the same network (global).

### Variant Effect Prediction using AlphaGenome

We leveraged AlphaGenome (*45*) to perform in-silico analysis of perturbations to regulatory regions identified by the model. Using variant prediction libraries in AlphaGenome, we compared baseline expression levels to variants with the regulatory region removed. We performed a prediction for each variant. Baseline expression levels were calculated by using sequences extracted from Ensembl REST API for the coordinates of the region in the GRCh38.p14 assembly. Graphs were plotted using AlphaGenome visualization libraries and saved as supplementary figures. Additionally, we predicted these variants in mouse by setting the organism to Mus Musculus, using AlphaGenome’s GRCm38.p6 assembly.

### Androgen receptor expression across species

AR expression was taken from the Paipu panmammalian cancer transcriptomic atlas (*7*), which harmonizes RNA-seq data across species; values are TMM-normalized log-CPM. Species with at least 10 tumor samples were kept (12 non-human species), and human samples were split into adult and pediatric. Each non-human species was compared with adult human and with pediatric human using a two-sided Wilcoxon rank-sum (Mann-Whitney U) test, with Benjamini-Hochberg adjustment over the 24 comparisons (Table S7).

### Species ranking in Model6 selected regions

For each species we computed the Spearman correlation between its phyloP scores and human across the 116 Model6 regions. Euarchonta (non-human primates, *Tupaia* and *Galeopterus*) were excluded from the ranking because shared ancestry accounts for their similarity to human. To assess uncertainty, we resampled the 116 regions with replacement 1,000 times, recomputed all correlations, and report 95% intervals, each species’ median rank, and the proportion of resamples in which it ranked in the top ten (Table S3). We tested the association between each species’ correlation and adult body mass from PanTHERIA(*46*) with a Spearman test (Figure S3).

### Web Tool for Computing Human-Species correlation

We developed a publicly available web application for calculating human-species spearman correlation, available at https://graimlab.github.io/PanmammalianWebpage/. The application was developed with the React framework for JavaScript and Vite build system. Hosting is provided freely by GitHub Pages and computations performed by the website are client sided.

The website consists of three panels. The first panel allows user input in the form of a newline delimited list of gene symbols. This list is used to subset the regulatory regions considered when performing human-species spearman correlation calculations. The second panel displays the resulting correlation values ranked in descending order. Results can be downloaded as a three-column TSV file containing species, cancer type and correlation value. This panel also supports filtering by cancer type, allowing users to view correlation values corresponding to regulatory regions associated with individual cancer categories. Both the ranked list panel and visualization panel include an option to exclude primate correlation values from display, given that primates will always have the highest correlation values relative to humans based on evolutionary proximity. In addition, the website provides links to the publication, lab website and project repository.

## Acknowledgments

Acknowledgments follow the references and notes list but are not numbered. Start with text that acknowledges non-author contributions (including disclosure of any editing services or AI-assisted technologies used in preparation of the manuscript), then complete each of the sections below as separate paragraphs.

## Funding

This work was supported by:

National Institutes of Health grant R01CA265907 (KG, JAC)

## Author contributions

Conceptualization: GP, LAS, JAC, KG

Methodology: GP, LAS, NPG, GVD, BSS, JAC, KG

Investigation: GP, LAS, JAC, KG

Visualization: GP, LAS, NPG, GVD, BSS, JAC, KG

Funding acquisition: JAC, KG

Project administration: JAC, KG

Supervision: JAC, KG

Writing – original draft: GP, LAS, NPG, GVD, BSS, JAC, KG

Writing – review & editing: GP, LAS, NPG, GVD, BSS, JAC, KG

## Competing interests

The authors declare that they have no competing interests.

## Data, code, and materials availability

All data, code, and materials used in the analysis are available to any researcher for purposes of reproducing or extending the analysis. Code is available at https://github.com/GraimLab/CancerIncidencePrediction and CRE data available at https://graimlab.github.io/PanmammalianWebpage/.

## Supplementary Materials

Figs. S1 to S9

Tables S1 to S7

Data S1

Supplementary_captions.docx

## Notes

https://graimlab.github.io/PanmammalianWebpage/

### Competing Interest Statement

The authors have declared no competing interest.

## Bibliography

1. A. Jassim, E. P. Rahrmann, B. D. Simons, R. J. Gilbertson, Cancers make their own luck: theories of cancer origins. Nat. Rev. Cancer 23, 710–724 (2023).

2. L. Laplane, C. C. Maley, The evolutionary theory of cancer: challenges and potential solutions. Nat. Rev. Cancer 24, 718–733 (2024).

3. O. Vincze, P. Minias, A. Corthay, F. Colchero, J.-F. Lemaître, L. Maille, T. Malkócs, J. Hagemann, D. A. Conde, S. Pavard, A. M. Dujon, B. Ujvari, F. Thomas, A. M. Boddy, C. C. Maley, D. Chevallier, T. Sepp, T. Pradeu, M. Giraudeau, Immunological surveillance against cancer across mammals. Nat. Commun. 16, 10333 (2025).

4. O. Vincze, B. Spada, D. Bilder, A. Cagan, J. DeGregori, V. Gorbunova, C. C. Maley, J. D. Schiffman, A. Seluanov, M. Giraudeau, T. Pradeu, Advancing cancer research via comparative oncology. Nat. Rev. Cancer 25, 740–748 (2025).

5. X. Zhang, M. Li, X. Tong, W. Chen, G. Liu, P. Zhu, J. Du, Y. Sun, X. Wang, X. Zhou, Longer-lived mammals exhibit greater evolutionary conservatism and epigenetic modification at cancer-associated loci. Nat. Commun. 17, 9468 (2026).

6. K. Kersten, K. E. De Visser, M. H. Van Miltenburg, J. Jonkers, Genetically engineered mouse models in oncology research and cancer medicine. EMBO Mol. Med. 9, 137–153 (2017).

7. B. S. Smith, L. A. Smith, J.-H. Lee, J. A. Cahill, K. Graim, The Paipu framework enables creation of a large-scale mammalian cancer transcriptomics atlas.

8. J. A. Cahill, L. A. Smith, S. Gottipati, T. S. Torabi, K. Graim, Bringing the Genomic Revolution to Comparative Oncology: Human and Dog Cancers. Annu. Rev. Biomed. Data Sci. 7, 107–129 (2024).

9. K. Graim, D. Gorenshteyn, D. G. Robinson, N. J. Carriero, J. A. Cahill, R. Chakrabarti, M. H. Goldschmidt, A. C. Durham, J. Funk, J. D. Storey, V. N. Kristensen, C. L. Theesfeld, K. U. Sorenmo, O. G. Troyanskaya, Modeling molecular development of breast cancer in canine mammary tumors. Genome Res. 31, 337–347 (2021).

10. D. P. Genereux, K. Megquier, R. Swofford, J. Turner-Maier, M. White, C. Husted, H. Gardner, C. Painter, C. London, The shared selection landscape of dog and human cancers.

11. A. A. Seyhan, Lost in translation: the valley of death across preclinical and clinical divide – identification of problems and overcoming obstacles. Transl. Med. Commun. 4, 18 (2019).

12. I. W. Mak, N. Evaniew, M. Ghert, Lost in translation: animal models and clinical trials in cancer treatment.

13. H. Hong, Z. Zhao, X. Huang, C. Guo, H. Zhao, G.-D. Wang, Y.-P. Zhang, J. Zhao, J. Shi, Q.-F. Wu, Y. Jiang, Y. Wang, L. M. Li, Z. Du, Y. Q. Zhang, Y. Xiong, Comparative Proteome and Cis-Regulatory Element Analysis Reveals Specific Molecular Pathways Conserved in Dog and Human Brains. Mol. Cell. Proteomics 21, 100261 (2022).

14. D. Schmidt, M. D. Wilson, B. Ballester, P. C. Schwalie, G. D. Brown, A. Marshall, C. Kutter, S. Watt, C. P. Martinez-Jimenez, S. Mackay, I. Talianidis, P. Flicek, D. T. Odom, Five-Vertebrate ChIP-seq Reveals the Evolutionary Dynamics of Transcription Factor Binding. Science 328, 1036–1040 (2010).

15. K. H. Son, M. B. D. Aldonza, A.-R. Nam, K.-H. Lee, J.-W. Lee, K.-J. Shin, K. Kang, J.-Y. Cho, Integrative mapping of the dog epigenome: Reference annotation for comparative intertissue and cross-species studies. Sci. Adv.

16. L. Aresu, E. Mazzone, L. Marconato, A. Fanelli, L. Cascione, F. Bertoni, The Genetic Landscape of Canine Tumors: Insights from the Canine Cancer Genome Atlas (CCGA). In Review [Preprint] (2024). 10.21203/rs.3.rs-5025541/v1.

17. I. Takan, M. Hortenhuber, N. Salokorpi, R. Bokhari, C. Araujo, I. Quintero, S. Ezer, F. Mottaghitalab, A. Raman, D. Consortium, T. Jokinen, P. Syrja, D. Bannasch, A. Iivanainen, M. K. Hytonen, J. Kere, H. Lohi, C. O. Daub, The DoGA Consortium Atlas of Canine Enhancers and Promoters Across Tissues and Development.

18. Z. T. Compton, W. Mellon, V. K. Harris, S. Rupp, D. Mallo, S. E. Kapsetaki, M. Wilmot, R. Kennington, K. Noble, C. Baciu, L. N. Ramirez, A. Peraza, B. Martins, S. Sudhakar, S. Aksoy, G. Furukawa, O. Vincze, M. Giraudeau, E. G. Duke, S. Spiro, E. Flach, H. Davidson, C. I. Li, A. Zehnder, T. A. Graham, B. V. Troan, T. M. Harrison, M. Tollis, J. D. Schiffman, C. A. Aktipis, L. M. Abegglen, C. C. Maley, A. M. Boddy, Cancer Prevalence across Vertebrates. Cancer Discov. 15, 227–244 (2025).

19. O. Vincze, F. Colchero, J.-F. Lemaître, D. A. Conde, S. Pavard, M. Bieuville, A. O. Urrutia, B. Ujvari, A. M. Boddy, C. C. Maley, F. Thomas, M. Giraudeau, Cancer risk across mammals. Nature 601, 263–267 (2022).

20. M. Tollis, A. K. Schneider-Utaka, C. C. Maley, The Evolution of Human Cancer Gene Duplications across Mammals. Mol. Biol. Evol. 37, 2875–2886 (2020).

21. A. M. Dujon, J. Courtalon, K. Asselin, F. Thomas, The cost of fame for popular species: strong risk of biases in comparative oncology of captive species.

22. L. M. Abegglen, A. F. Caulin, A. Chan, K. Lee, R. Robinson, M. S. Campbell, W. K. Kiso, D. L. Schmitt, P. J. Waddell, S. Bhaskara, S. T. Jensen, C. C. Maley, J. D. Schiffman, Potential Mechanisms for Cancer Resistance in Elephants and Comparative Cellular Response to DNA Damage in Humans. JAMA 314, 1850 (2015).

23. A. Vicens, D. Posada, Selective Pressures on Human Cancer Genes along the Evolution of Mammals. Genes 9, 582 (2018).

24. H. V. Siddle, A. Kreiss, C. Tovar, C. K. Yuen, Y. Cheng, K. Belov, K. Swift, A.-M. Pearse, R. Hamede, M. E. Jones, K. Skjødt, G. M. Woods, J. Kaufman, Reversible epigenetic down-regulation of MHC molecules by devil facial tumour disease illustrates immune escape by a contagious cancer. Proc. Natl. Acad. Sci. 110, 5103–5108 (2013).

25. The ICGC/TCGA Pan-Cancer Analysis of Whole Genomes Consortium, L. A. Aaltonen, F. Abascal, A. Abeshouse, H. Aburatani, D. J. Adams, N. Agrawal, K. S. Ahn, S.-M. Ahn, H. Aikata, R. Akbani, K. C. Akdemir, H. Al-Ahmadie, S. T. Al-Sedairy, F. Al-Shahrour, M. Alawi, M. Albert, K. Aldape, L. B. Alexandrov, A. Ally, K. Alsop, E. G. Alvarez, F. Amary, S. B. Amin, B. Aminou, O. Ammerpohl, M. J. Anderson, Y. Ang, D. Antonello, P. Anur, S. Aparicio, E. L. Appelbaum, Y. Arai, A. Aretz, K. Arihiro, S. Ariizumi, J. Armenia, L. Arnould, S. Asa, Y. Assenov, G. Atwal, S. Aukema, J. T. Auman, M. R. R. Aure, P. Awadalla, M. Aymerich, G. D. Bader, A. Baez-Ortega, M. H. Bailey, P. J. Bailey, M. Balasundaram, S. Balu, P. Bandopadhayay, R. E. Banks, S. Barbi, A. P. Barbour, J. Barenboim, J. Barnholtz-Sloan, H. Barr, E. Barrera, J. Bartlett, J. Bartolome, C. Bassi, O. F. Bathe, D. Baumhoer, P. Bavi, S. B. Baylin, W. Bazant, D. Beardsmore, T. A. Beck, S. Behjati, A. Behren, B. Niu, C. Bell, S. Beltran, C. Benz, A. Berchuck, A. K. Bergmann, E. N. Bergstrom, B. P. Berman, D. M. Berney, S. H. Bernhart, R. Beroukhim, M. Berrios, S. Bersani, J. Bertl, M. Betancourt, V. Bhandari, S. G. Bhosle, A. V. Biankin, M. Bieg, D. Bigner, H. Binder, E. Birney, M. Birrer, N. K. Biswas, B. Bjerkehagen, T. Bodenheimer, L. Boice, G. Bonizzato, J. S. De Bono, A. Boot, M. S. Bootwalla, A. Borg, A. Borkhardt, K. A. Boroevich, I. Borozan, C. Borst, M. Bosenberg, M. Bosio, J. Boultwood, G. Bourque, P. C. Boutros, G. S. Bova, D. T. Bowen, R. Bowlby, D. D. L. Bowtell, S. Boyault, R. Boyce, J. Boyd, A. Brazma, P. Brennan, D. S. Brewer, A. B. Brinkman, R. G. Bristow, R. R. Broaddus, J. E. Brock, M. Brock, A. Broeks, A. N. Brooks, D. Brooks, B. Brors, S. Brunak, T. J. C. Bruxner, A. L. Bruzos, A. Buchanan, I. Buchhalter, C. Buchholz, S. Bullman, H. Burke, B. Burkhardt, K. H. Burns, J. Busanovich, C. D. Bustamante, A. P. Butler, A. J. Butte, N. J. Byrne, A.-L. Børresen-Dale, S. J. Caesar-Johnson, A. Cafferkey, D. Cahill, C. Calabrese, C. Caldas, F. Calvo, N. Camacho, P. J. Campbell, E. Campo, C. Cantù, S. Cao, T. E. Carey, J. Carlevaro-Fita, R. Carlsen, I. Cataldo, M. Cazzola, J. Cebon, R. Cerfolio, D. E. Chadwick, D. Chakravarty, D. Chalmers, C. W. Y. Chan, K. Chan, M. Chan-Seng-Yue, V. S. Chandan, D. K. Chang, S. J. Chanock, L. A. Chantrill, A. Chateigner, N. Chatterjee, K. Chayama, H.-W. Chen, J. Chen, K. Chen, Y. Chen, Z. Chen, A. D. Cherniack, J. Chien, Y.-E. Chiew, S.-F. Chin, J. Cho, S. Cho, J. K. Choi, W. Choi, C. Chomienne, Z. Chong, S. P. Choo, A. Chou, A. N. Christ, E. L. Christie, E. Chuah, C. Cibulskis, K. Cibulskis, S. Cingarlini, P. Clapham, A. Claviez, S. Cleary, N. Cloonan, M. Cmero, C. C. Collins, A. A. Connor, S. L. Cooke, C. S. Cooper, L. Cope, V. Corbo, M. G. Cordes, S. M. Cordner, I. Cortés-Ciriano, K. Covington, P. A. Cowin, B. Craft, D. Craft, C. J. Creighton, Y. Cun, E. Curley, I. Cutcutache, K. Czajka, B. Czerniak, R. A. Dagg, L. Danilova, M. V. Davi, N. R. Davidson, H. Davies, I. J. Davis, B. N. Davis-Dusenbery, K. J. Dawson, F. M. De La Vega, R. De Paoli-Iseppi, T. Defreitas, A. P. D. Tos, O. Delaneau, J. A. Demchok, J. Demeulemeester, G. M. Demidov, D. Demircioğlu, N. M. Dennis, Pan-cancer analysis of whole genomes. Nature 578, 82–93 (2020).

26. M. J. Christmas, I. M. Kaplow, D. P. Genereux, M. X. Dong, G. M. Hughes, X. Li, P. F. Sullivan, A. G. Hindle, G. Andrews, J. C. Armstrong, M. Bianchi, A. M. Breit, M. Diekhans, C. Fanter, N. M. Foley, D. B. Goodman, L. Goodman, K. C. Keough, B. Kirilenko, A. Kowalczyk, C. Lawless, A. L. Lind, J. R. S. Meadows, L. R. Moreira, R. W. Redlich, L. Ryan, R. Swofford, A. Valenzuela, F. Wagner, O. Wallerman, A. R. Brown, J. Damas, K. Fan, J. Gatesy, J. Grimshaw, J. Johnson, S. V. Kozyrev, A. J. Lawler, V. D. Marinescu, K. M. Morrill, A. Osmanski, N. S. Paulat, B. N. Phan, S. K. Reilly, D. E. Schäffer, C. Steiner, M. A. Supple, A. P. Wilder, M. E. Wirthlin, J. R. Xue, Zoonomia Consortium§, B. W. Birren, S. Gazal, R. M. Hubley, K.-P. Koepfli, T. Marques-Bonet, W. K. Meyer, M. Nweeia, P. C. Sabeti, B. Shapiro, A. F. A. Smit, M. S. Springer, E. C. Teeling, Z. Weng, M. Hiller, D. L. Levesque, H. A. Lewin, W. J. Murphy, A. Navarro, B. Paten, K. S. Pollard, D. A. Ray, I. Ruf, O. A. Ryder, A. R. Pfenning, K. Lindblad-Toh, E. K. Karlsson, G. Andrews, J. C. Armstrong, M. Bianchi, B. W. Birren, K. R. Bredemeyer, A. M. Breit, M. J. Christmas, H. Clawson, J. Damas, F. Di Palma, M. Diekhans, M. X. Dong, E. Eizirik, K. Fan, C. Fanter, N. M. Foley, K. Forsberg-Nilsson, C. J. Garcia, J. Gatesy, S. Gazal, D. P. Genereux, L. Goodman, J. Grimshaw, M. K. Halsey, A. J. Harris, G. Hickey, M. Hiller, A. G. Hindle, R. M. Hubley, G. M. Hughes, J. Johnson, D. Juan, I. M. Kaplow, E. K. Karlsson, K. C. Keough, B. Kirilenko, K.-P. Koepfli, J. M. Korstian, A. Kowalczyk, S. V. Kozyrev, A. J. Lawler, C. Lawless, T. Lehmann, D. L. Levesque, H. A. Lewin, X. Li, A. Lind, K. Lindblad-Toh, A. Mackay-Smith, V. D. Marinescu, T. Marques-Bonet, V. C. Mason, J. R. S. Meadows, W. K. Meyer, J. E. Moore, L. R. Moreira, D. D. Moreno-Santillan, K. M. Morrill, G. Muntané, W. J. Murphy, A. Navarro, M. Nweeia, S. Ortmann, A. Osmanski, B. Paten, N. S. Paulat, A. R. Pfenning, B. N. Phan, K. S. Pollard, H. E. Pratt, D. A. Ray, S. K. Reilly, J. R. Rosen, I. Ruf, L. Ryan, O. A. Ryder, P. C. Sabeti, D. E. Schäffer, A. Serres, B. Shapiro, A. F. A. Smit, M. Springer, C. Srinivasan, C. Steiner, J. M. Storer, K. A. M. Sullivan, P. F. Sullivan, E. Sundström, M. A. Supple, R. Swofford, J.-E. Talbot, E. Teeling, J. Turner-Maier, A. Valenzuela, F. Wagner, O. Wallerman, C. Wang, J. Wang, Z. Weng, A. P. Wilder, M. E. Wirthlin, J. R. Xue, X. Zhang, Evolutionary constraint and innovation across hundreds of placental mammals. Science 380, eabn3943 (2023).

27. A. Shepard, J. L. Kissil, The use of non-traditional models in the study of cancer resistance—the case of the naked mole rat. Oncogene 39, 5083–5097 (2020).

28. H. R. Helms, A. E. Davies, C. E. Schutt, E. M. Langer, R. Duhen, P. D. Sinawang, D. Akin, U. Demirci, S. C. Esener, R. C. Fitzgerald, L. E. Bertassoni, Engineering and biofabrication of early cancer models. Nat. Rev. Bioeng. 4, 134–152 (2025).

29. H. Zou, T. Hastie, Regularization and Variable Selection Via the Elastic Net. J. R. Stat. Soc. Ser. B Stat. Methodol. 67, 301–320 (2005).

30. I. M. Kaplow, A. J. Lawler, D. E. Schäffer, C. Srinivasan, H. H. Sestili, M. E. Wirthlin, B. N. Phan, K. Prasad, A. R. Brown, X. Zhang, K. Foley, D. P. Genereux, Zoonomia Consortium**, E. K. Karlsson, K. Lindblad-Toh, W. K. Meyer, A. R. Pfenning, G. Andrews, J. C. Armstrong, M. Bianchi, B. W. Birren, K. R. Bredemeyer, A. M. Breit, M. J. Christmas, H. Clawson, J. Damas, F. Di Palma, M. Diekhans, M. X. Dong, E. Eizirik, K. Fan, C. Fanter, N. M. Foley, K. Forsberg-Nilsson, C. J. Garcia, J. Gatesy, S. Gazal, D. P. Genereux, L. Goodman, J. Grimshaw, M. K. Halsey, A. J. Harris, G. Hickey, M. Hiller, A. G. Hindle, R. M. Hubley, G. M. Hughes, J. Johnson, D. Juan, I. M. Kaplow, E. K. Karlsson, K. C. Keough, B. Kirilenko, K.-P. Koepfli, J. M. Korstian, A. Kowalczyk, S. V. Kozyrev, A. J. Lawler, C. Lawless, T. Lehmann, D. L. Levesque, H. A. Lewin, X. Li, A. Lind, K. Lindblad-Toh, A. Mackay-Smith, V. D. Marinescu, T. Marques-Bonet, V. C. Mason, J. R. S. Meadows, W. K. Meyer, J. E. Moore, L. R. Moreira, D. D. Moreno-Santillan, K. M. Morrill, G. Muntané, W. J. Murphy, A. Navarro, M. Nweeia, S. Ortmann, A. Osmanski, B. Paten, N. S. Paulat, A. R. Pfenning, B. N. Phan, K. S. Pollard, H. E. Pratt, D. A. Ray, S. K. Reilly, J. R. Rosen, I. Ruf, L. Ryan, O. A. Ryder, P. C. Sabeti, D. E. Schäffer, A. Serres, B. Shapiro, A. F. A. Smit, M. Springer, C. Srinivasan, C. Steiner, J. M. Storer, K. A. M. Sullivan, P. F. Sullivan, E. Sundström, M. A. Supple, R. Swofford, J.-E. Talbot, E. Teeling, J. Turner-Maier, A. Valenzuela, F. Wagner, O. Wallerman, C. Wang, J. Wang, Z. Weng, A. P. Wilder, M. E. Wirthlin, J. R. Xue, X. Zhang, Relating enhancer genetic variation across mammals to complex phenotypes using machine learning. Science 380, eabm7993 (2023).

31. K. S. Pollard, M. J. Hubisz, K. R. Rosenbloom, A. Siepel, Detection of nonneutral substitution rates on mammalian phylogenies. Genome Res. 20, 110–121 (2010).

32. A. Kowalczyk, W. K. Meyer, R. Partha, W. Mao, N. L. Clark, M. Chikina, RERconverge: an R package for associating evolutionary rates with convergent traits. Bioinformatics 35, 4815–4817 (2019).

33. N. Barts, R. H. Bhatt, C. Toner, W. K. Meyer, J. D. Durrant, K. D. Kohl, Functional convergence in gastric lysozymes of foregut-fermenting rodents, ruminants, and primates is not attributed to convergent molecular evolution. Comp. Biochem. Physiol. B Biochem. Mol. Biol. 271, 110949 (2024).

34. Z.-N. Zhang, X. Lyu, S.-Z. Niu, D.-M. Xu, C.-G. Zou, Reconstructing mammalian lifespan evolution reveals strong phylogenetic effects and lifespan-associated genes. BMC Biol. 24, 127 (2026).

35. M. J. Hubisz, K. S. Pollard, A. Siepel, PHAST and RPHAST: phylogenetic analysis with space/time models. Brief. Bioinform. 12, 41–51 (2011).

36. F. Mölder, K. P. Jablonski, B. Letcher, M. B. Hall, C. H. Tomkins-Tinch, V. Sochat, J. Forster, S. Lee, S. O. Twardziok, A. Kanitz, A. Wilm, M. Holtgrewe, S. Rahmann, S. Nahnsen, J. Köster, Sustainable data analysis with Snakemake. F1000Research 10, 33 (2021).

37. Y. Benjamini, Y. Hochberg, On the Adaptive Control of the False Discovery Rate in Multiple Testing With Independent Statistics.

38. A. R. Quinlan, I. M. Hall, BEDTools: a flexible suite of utilities for comparing genomic features. Bioinformatics 26, 841–842 (2010).

39. Y. Luo, B. C. Hitz, I. Gabdank, J. A. Hilton, M. S. Kagda, B. Lam, Z. Myers, P. Sud, J. Jou, K. Lin, U. K. Baymuradov, K. Graham, C. Litton, S. R. Miyasato, J. S. Strattan, O. Jolanki, J.-W. Lee, F. Y. Tanaka, P. Adenekan, E. O’Neill, J. M. Cherry, New developments on the Encyclopedia of DNA Elements (ENCODE) data portal. Nucleic Acids Res. 48, D882–D889 (2020).

40. J. G. Tate, S. Bamford, H. C. Jubb, Z. Sondka, D. M. Beare, N. Bindal, H. Boutselakis, C. G. Cole, C. Creatore, E. Dawson, P. Fish, B. Harsha, C. Hathaway, S. C. Jupe, C. Y. Kok, K. Noble, L. Ponting, C. C. Ramshaw, C. E. Rye, H. E. Speedy, R. Stefancsik, S. L. Thompson, S. Wang, S. Ward, P. J. Campbell, S. A. Forbes, COSMIC: the Catalogue Of Somatic Mutations In Cancer. Nucleic Acids Res. 47, D941–D947 (2019).

41. J. Friedman, T. Hastie, R. Tibshirani, Regularization Paths for Generalized Linear Models via Coordinate Descent. J. Stat. Softw. 33 (2010).

42. J. K. Tay, B. Narasimhan, T. Hastie, Elastic Net Regularization Paths for All Generalized Linear Models. J. Stat. Softw. 106 (2023).

43. L. Kolberg, U. Raudvere, I. Kuzmin, P. Adler, J. Vilo, H. Peterson, g:Profiler—interoperable web service for functional enrichment analysis and gene identifier mapping (2023 update). Nucleic Acids Res. 51, W207–W212 (2023).

44. R. S. G. Sealfon, C. L. Theesfeld, J. Funk, N. Sauerwald, A. K. Wong, O. G. Troyanskaya, HumanBase: an interactive AI platform for human biology. Nat. Methods 23, 483–484 (2026).

45. Ž. Avsec, N. Latysheva, J. Cheng, G. Novati, K. R. Taylor, T. Ward, C. Bycroft, L. Nicolaisen, E. Arvaniti, J. Pan, R. Thomas, V. Dutordoir, M. Perino, S. De, A. Karollus, A. Gayoso, T. Sargeant, A. Mottram, L. H. Wong, P. Drotár, A. Kosiorek, A. Senior, R. Tanburn, T. Applebaum, S. Basu, D. Hassabis, P. Kohli, Advancing regulatory variant effect prediction with AlphaGenome. Nature 649, 1206–1218 (2026).

46. K. E. Jones, J. Bielby, M. Cardillo, S. A. Fritz, J. O’Dell, C. D. L. Orme, K. Safi, W. Sechrest, E. H. Boakes, C. Carbone, C. Connolly, M. J. Cutts, J. K. Foster, R. Grenyer, M. Habib, C. A. Plaster, S. A. Price, E. A. Rigby, J. Rist, A. Teacher, O. R. P. Bininda-Emonds, J. L. Gittleman, G. M. Mace, A. Purvis, PanTHERIA: a species-level database of life history, ecology, and geography of extant and recently extinct mammals: Ecological Archives E090-184. Ecology 90, 2648–2648 (2009).

47. G. Mastrangelo, J. Coindre, F. Ducimetière, A. P. Dei Tos, E. Fadda, J. Blay, A. Buja, U. Fedeli, L. Cegolon, A. Frasson, D. Ranchère-Vince, C. Montesco, I. Ray-Coquard, C. R. Rossi, Incidence of soft tissue sarcoma and beyond: A population-based prospective study in 3 European regions. Cancer 118, 5339–5348 (2012).

48. D. E. Gyorki, P. F. M. Choong, J. Slavin, M. A. Henderson, Importance of preoperative diagnosis for management of patients with suspected retroperitoneal sarcoma. ANZ J. Surg. 88, 274–277 (2018).

49. D. L. Gustafson, D. L. Duval, D. P. Regan, D. H. Thamm, Canine sarcomas as a surrogate for the human disease. Pharmacol. Ther. 188, 80–96 (2018).

50. K. S. Pollard, S. R. Salama, B. King, Forces Shaping the Fastest Evolving Regions in the Human Genome (2006). 10. 1371/journal.pgen.0020168.

51. K. I. Savage, D. P. Harkin, BRCA 1, a ‘complex’ protein involved in the maintenance of genomic stability. FEBS J. 282, 630–646 (2015).

52. K. C. Valkenburg, B. O. Williams, Mouse Models of Prostate Cancer. Prostate Cancer 2011, 1–22 (2011).

53. C. Hwang, S. F. Boj, H. Clevers, D. A. Tuveson, Preclinical models of pancreatic ductal adenocarcinoma. J. Pathol. 238, 197–204 (2016).

54. R. L. Perlman, Mouse Models of Human Disease: An Evolutionary Perspective. *Evol. Med. Public Health*, eow014 (2016).

55. J. H. Oh, J.-Y. Cho, Comparative oncology: overcoming human cancer through companion animal studies. Exp. Mol. Med. 55, 725–734 (2023).

56. M. Sander, B. F. Trump, C. C. Harris, The 23rd Aspen Cancer Conference: Mechanisms of toxicity, carcinogenesis, cancer prevention and cancer therapy 2008. Mol. Carcinog. 48, 465–478 (2009).

57. Y. Yu, A. Krupa, R. I. Keesler, G. C. M. Grinwis, M. De Ruijsscher, J. De Vos, M. A. M. Groenen, R. P. M. A. Crooijmans, Familial follicular cell thyroid carcinomas in a large number of Dutch German longhaired pointers. Vet. Comp. Oncol. 20, 227–234 (2022).

58. E. Eizirik, W. J. Murphy, K.-P. Koepfli, W. E. Johnson, J. W. Dragoo, R. K. Wayne, S. J. O’Brien, Pattern and timing of diversification of the mammalian order Carnivora inferred from multiple nuclear gene sequences. Mol. Phylogenet. Evol. 56, 49–63 (2010).

59. W. E. Johnson, E. Eizirik, J. Pecon-Slattery, W. J. Murphy, A. Antunes, E. Teeling, S. J. O’Brien, The Late Miocene Radiation of Modern Felidae: A Genetic Assessment. Science 311, 73–77 (2006).

60. J. M. Dobson, Significant advances in veterinary oncology – 60 years on. J. Small Anim. Pract. 60, 711–722 (2019).

61. L. Sommerville, J. Howard, S. Evans, P. Kelly, A. McCann, Comparative gene expression study highlights molecular similarities between triple negative breast cancer tumours and feline mammary carcinomas. Vet. Comp. Oncol. 20, 535–538 (2022).

62. V. Bouvard, D. Loomis, K. Z. Guyton, Y. Grosse, F. E. Ghissassi, L. Benbrahim-Tallaa, N. Guha, H. Mattock, K. Straif, Carcinogenicity of consumption of red and processed meat. Lancet Oncol. 16, 1599–1600 (2015).

63. M. G. Knize, C. P. Salmon, J. S. Felton, Mutagenic activity and heterocyclic amine carcinogens in commercial pet foods. Mutat. Res. Toxicol. Environ. Mutagen. 539, 195–201 (2003).

64. C. Van Rooijen, G. Bosch, C. I. Butré, A. F. B. Van Der Poel, P. A. Wierenga, L. Alexander, W. H. Hendriks, Urinary excretion of dietary Maillard reaction products in healthy adult female cats1,2. J. Anim. Sci. 94, 185–195 (2016).

65. C. A. Heinlein, C. Chang, Androgen Receptor in Prostate Cancer. Endocr. Rev. 25, 276–308 (2004).

66. C. S. Grasso, Y.-M. Wu, D. R. Robinson, X. Cao, S. M. Dhanasekaran, A. P. Khan, M. J. Quist, X. Jing, R. J. Lonigro, J. C. Brenner, I. A. Asangani, B. Ateeq, S. Y. Chun, J. Siddiqui, L. Sam, M. Anstett, R. Mehra, J. R. Prensner, N. Palanisamy, G. A. Ryslik, F. Vandin, B. J. Raphael, L. P. Kunju, D. R. Rhodes, K. J. Pienta, A. M. Chinnaiyan, S. A. Tomlins, The mutational landscape of lethal castration-resistant prostate cancer. Nature 487, 239–243 (2012).

67. N. Vandamme, G. Denecker, K. Bruneel, G. Blancke, Ö. Akay, J. Taminau, J. De Coninck, E. De Smedt, N. Skrypek, W. Van Loocke, J. Wouters, D. Nittner, C. Köhler, D. S. Darling, P. F. Cheng, M. I. G. Raaijmakers, M. P. Levesque, U. G. Mallya, M. Rafferty, B. Balint, W. M. Gallagher, L. Brochez, D. Huylebroeck, J. J. Haigh, V. Andries, F. Rambow, P. Van Vlierberghe, S. Goossens, J. J. Van Den Oord, J.-C. Marine, G. Berx, The EMT Transcription Factor ZEB2 Promotes Proliferation of Primary and Metastatic Melanoma While Suppressing an Invasive, Mesenchymal-Like Phenotype. Cancer Res. 80, 2983–2995 (2020).

68. J. Qin, T. Zhu, W. Wu, H. Chen, Y. He, Long Non-Coding RNA PCED1B-AS1 Promotes the Progression of Clear Cell Renal Cell Carcinoma Through miR-484/ZEB1 Axis. OncoTargets Ther. Volume 14, 393–402 (2021).

69. H. Yoshida, M. Miyachi, K. Ouchi, Y. Kuwahara, K. Tsuchiya, T. Iehara, E. Konishi, A. Yanagisawa, H. Hosoi, Identification of *COL3A1* and *RAB2A* as novel translocation partner genes of *PLAG1* in lipoblastoma. Genes. Chromosomes Cancer 53, 606–611 (2014).

70. J. Zhou, Y. Yang, H. Zhang, S. Luan, X. Xiao, X. Li, P. Fang, Q. Shang, L. Chen, X. Zeng, Y. Yuan, Overexpressed COL3A1 has prognostic value in human esophageal squamous cell carcinoma and promotes the aggressiveness of esophageal squamous cell carcinoma by activating the NF-κB pathway. Biochem. Biophys. Res. Commun. 613, 193–200 (2022).

71. X. Mao, W. Li, Y. Guan, X. Kuai, J. Yuan, COL3A1 promotes gastric cancer progression by activating PI3K/AKT signaling. Cancer Gene Ther. 33, 417–426 (2026).

72. L. Maldonado, M. Brait, E. Izumchenko, S. Begum, A. Chatterjee, T. Sen, M. Loyo, A. Barbosa, M. L. Poeta, E. Makarev, A. Zhavoronkov, V. M. Fazio, R. Angioli, C. Rabitti, M. Ongenaert, W. Van Criekinge, M. G. Noordhuis, P. De Graeff, G. B. A. Wisman, A. G. J. Van Der Zee, M. O. Hoque, Integrated transcriptomic and epigenomic analysis of ovarian cancer reveals epigenetically silenced GULP1. Cancer Lett. 433, 242–251 (2018).

73. J. Y. Kim, J. H. Shin, M.-J. Kim, B. Choi, Y. Kang, J. Choi, S. H. Kim, D. Kwan, D.-H. Kim, E. Chun, K.-Y. Lee, PTK2 is a potential biomarker and therapeutic target for EGFR-or TLRs-induced lung cancer progression via the regulation of the cross-talk between EGFR-and TLRs-mediated signals. Biomark. Res. 12, 52 (2024).

74. K.-R. Cawthorne, A. Heath, V. Sharma, PFKP: A biomarker for prognosis, response to treatment and immune function of breast cancer. Int. J. Biol. Markers 41, 03936155261451883 (2026).

75. Z. Yang, S. Jiang, Y. Cheng, T. Li, W. Hu, Z. Ma, F. Chen, Y. Yang, FOXC1 in cancer development and therapy: deciphering its emerging and divergent roles. Ther. Adv. Med. Oncol. 9, 797–816 (2017).

76. J. E. Janečka, W. Miller, T. H. Pringle, F. Wiens, A. Zitzmann, K. M. Helgen, M. S. Springer, W. J. Murphy, Molecular and Genomic Data Identify the Closest Living Relative of Primates. Science 318, 792–794 (2007).

77. V. C. Mason, G. Li, P. Minx, J. Schmitz, G. Churakov, L. Doronina, A. D. Melin, N. J. Dominy, N. T.-L. Lim, M. S. Springer, R. K. Wilson, W. C. Warren, K. M. Helgen, W. J. Murphy, Genomic analysis reveals hidden biodiversity within colugos, the sister group to primates. Sci. Adv. 2, e1600633 (2016).

78. M. Nikaido, A. P. Rooney, N. Okada, Phylogenetic relationships among cetartiodactyls based on insertions of short and long interpersed elements: Hippopotamuses are the closest extant relatives of whales. Proc. Natl. Acad. Sci. 96, 10261–10266 (1999).

79. J. H. Geisler, J. M. Theodor, Hippopotamus and whale phylogeny. Nature 458, E1–E4 (2009).

80. Avsec, Ž., Latysheva, N., Cheng, J., et al. Advancing regulatory variant effect prediction with AlphaGenome. Nature 649, 1206–1218 (2026). 10.1038/s41586-025-10014-0

