## supplementary tables and figures for "The noncoding evolution of mammalian cancer"

### Supplementary figures

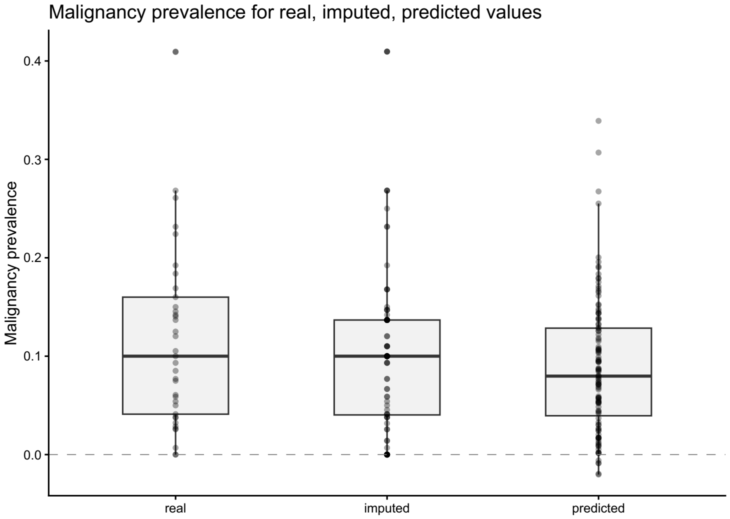


**Supplementary Figure 1. Malignancy prevalence of measured, imputed and predicted values.** Boxplots with each species shown as a point for the 37 species with measured malignancy prevalence (real), the 84 species whose prevalence was imputed from a relative in the same genus or family (imputed) and the 119 species for which Model 6 predicted prevalence (predicted). Boxes show the median and interquartile range. The dashed line marks zero; five of the 119 predicted values fall below zero. Median prevalence was 0.100 (real), 0.100 (imputed) and 0.080 (predicted). The three groups did not differ in pairwise Mann-Whitney tests (Holm-adjusted $p = 0.63$ real vs imputed, 0.42 real vs predicted, 0.63 imputed vs predicted; Supplementary Table 4).

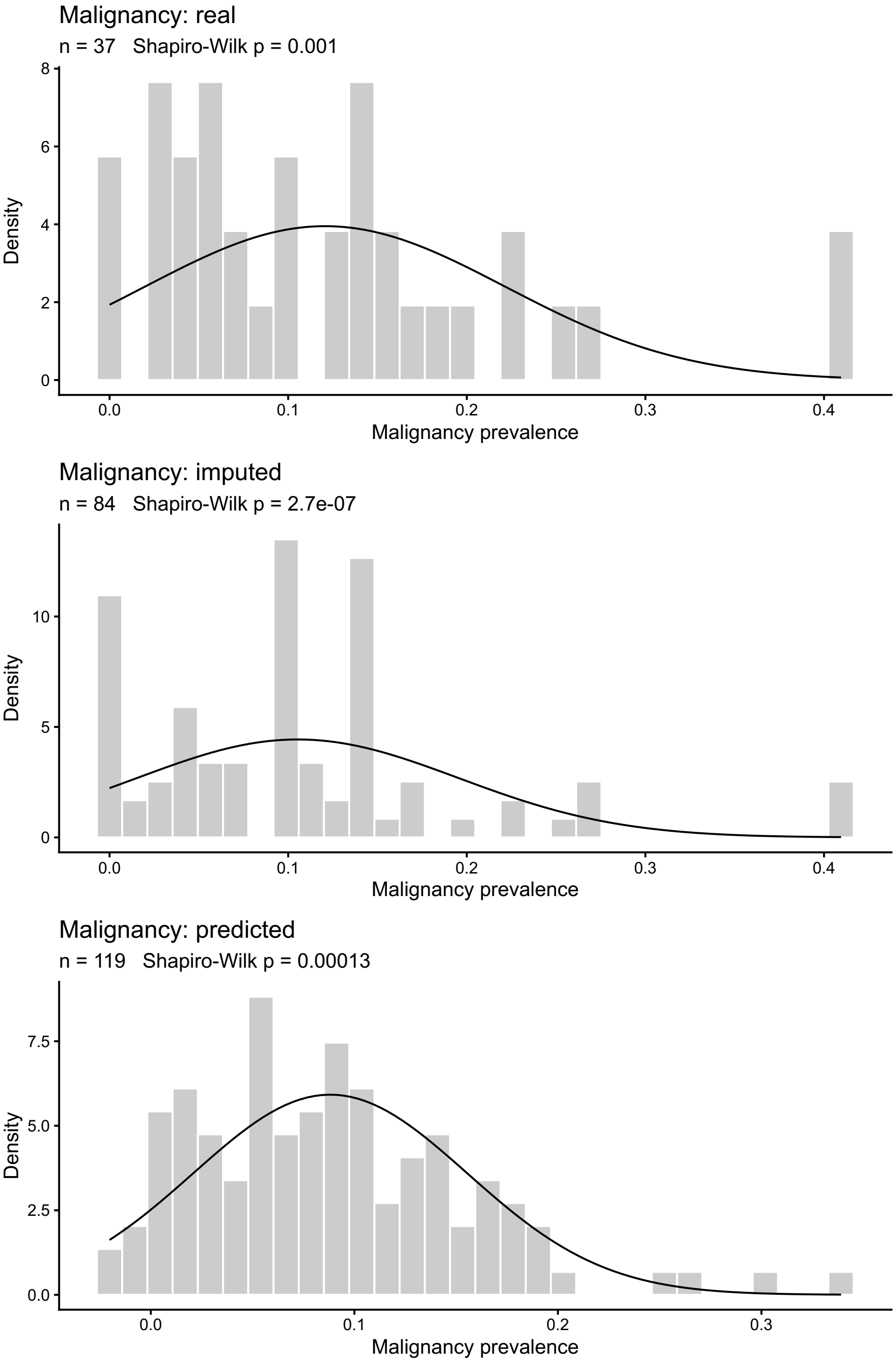


**Supplementary Figure 2. Distribution of malignancy prevalence in the measured, imputed and predicted groups.** Histograms of prevalence for the 37 measured, 84 imputed and 119 predicted values, each with a normal density curve drawn with the mean and standard deviation of that group. None of the three distributions is normal (Shapiro-Wilk $p = 0.001$ for measured, 2.7e-07 for imputed and 0.00013 for predicted), so rank-based tests and Spearman correlation were used.

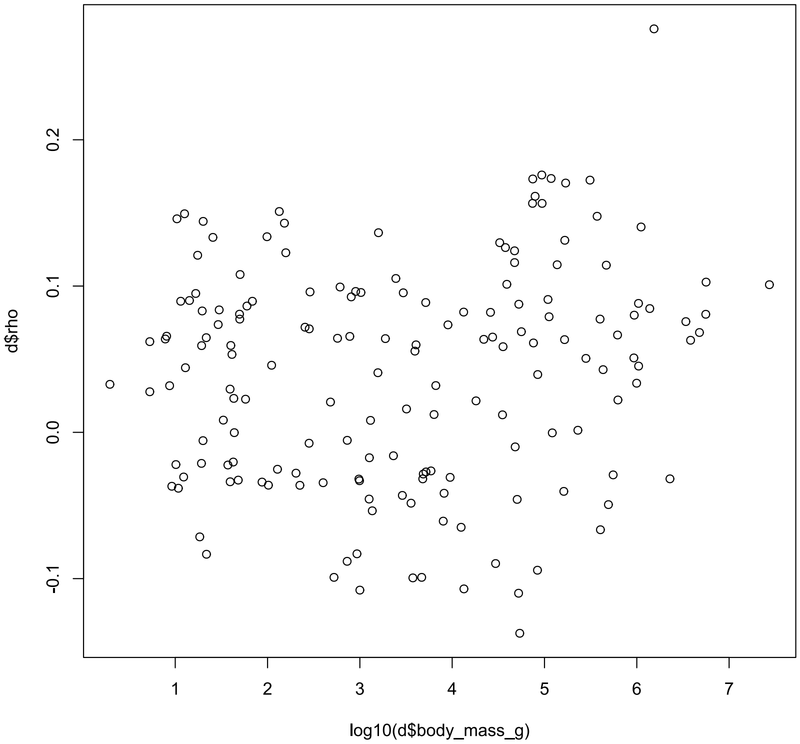


**Supplementary Figure 3. Correlation with human at the 116 Model 6 regions and adult body mass.** Each point is a species: Spearman correlation to human across the 116 Model 6 regions (y axis) against log10 adult body mass in grams from PanTHERIA (x axis), for the 166 species with a body mass value (of 178 matched species). The correlation is not significant (Spearman $rho = 0.13$, $p = 0.09$).

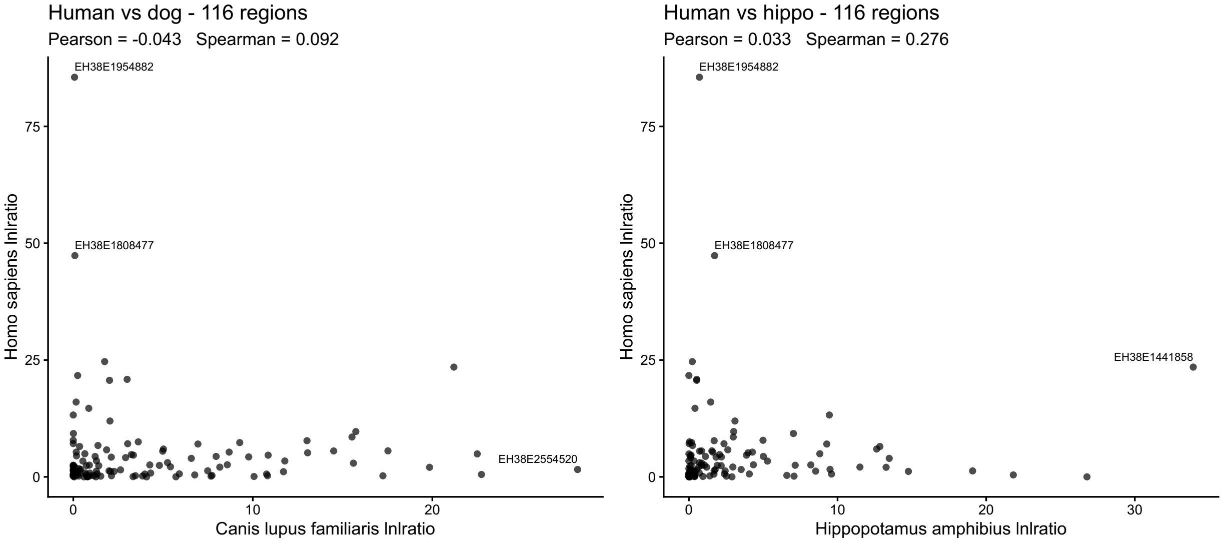


**Supplementary Figure 4. Human lnlratio against dog and hippopotamus lnlratio at the 116 Model 6 regions.** Each point is one region; the x axis is the lnlratio in dog (left) or hippopotamus (right) and the y axis the lnlratio in human. Pearson and Spearman correlations are given in the panel subtitles (dog: Pearson -0.043, Spearman 0.092; hippopotamus: Pearson 0.033, Spearman 0.276). The regions with the most extreme values are labelled by name.

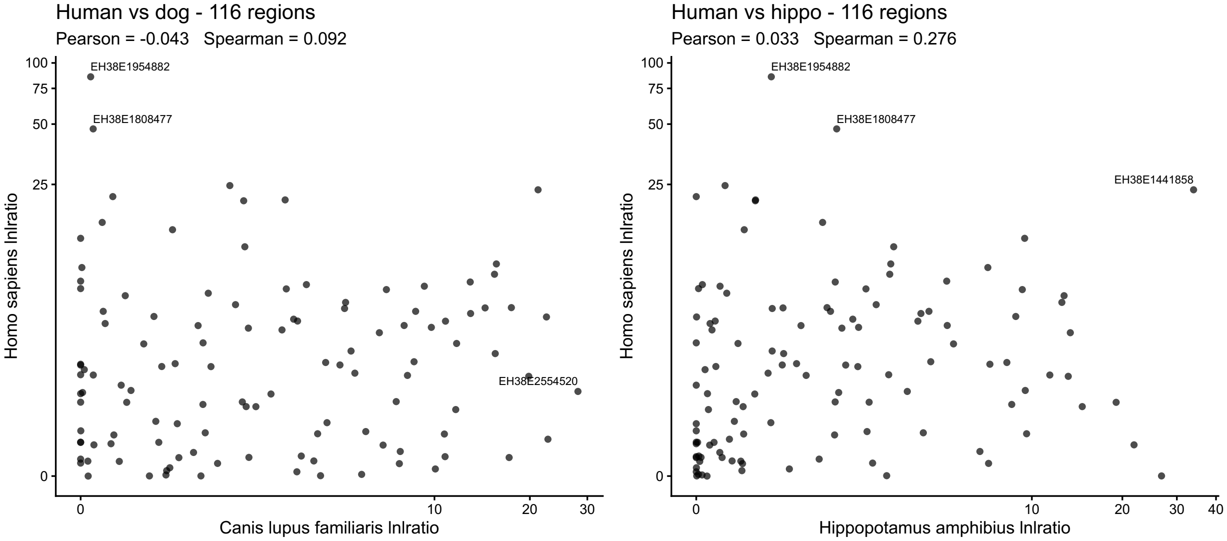


**Supplementary Figure 5.** As Supplementary Figure 4, with both axes on a log1p scale, which keeps the order of the regions and compresses the few extreme values**.**

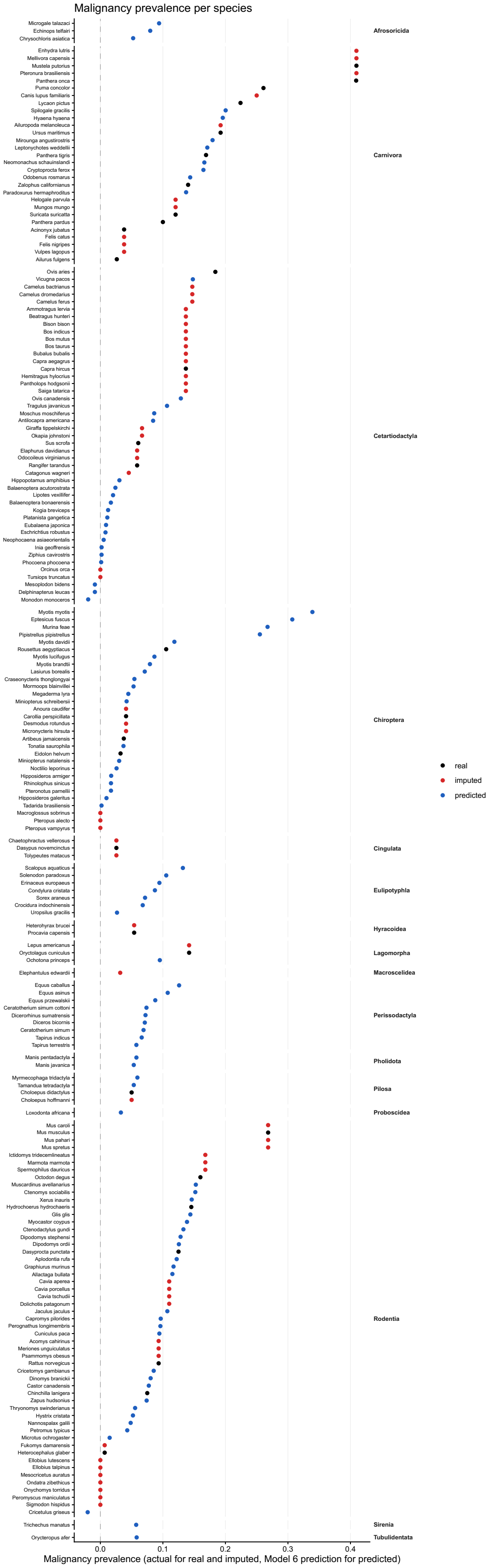

Malignancy prevalence per species
Afrosoricida
Microgale talazaci
Echinops telfairi
Chrysochloris asiatica
Carnivora
Enhydra lutris
Mellivora capensis
Mustela putorius
Pteronura brasiliensis
Panthera onca
Puma concolor
Canis lupus familiaris
Lycaon pictus
Spilogale gracilis
Hyaena hyaena
Ailuropoda melanoleuca
Ursus maritimus
Mirounga angustirostris
Leptonychotes weddellii
Panthera tigris
Neomonachus schauinslandi
Cryptoprocta ferox
Odobenus rosmarus
Zalophus californianus
Paradoxurus hermaphroditus
Helogale parvula
Mungos mungo
Suricata suricatta
Panthera pardus
Acinonyx jubatus
Felis catus
Felis nigripes
Vulpes lagopus
Ailurus fulgens
Cetartiodactyla
Ovis aries
Vicugna pacos
Camelus bactrianus
Camelus dromedarius
Camelus ferus
Ammotragus lervia
Beatragus hunteri
Bison bison
Bos indicus
Bos mutus
Bos taurus
Bubalus bubalis
Capra aegagrus
Capra hircus
Hemitragus hylocrius
Pantholops hodgsonii
Saiga tatarica
Ovis canadensis
Tragulus javanicus
Moschus moschiferus
Antilocapra americana
Giraffa tippelskirchi
Okapia johnstoni
Sus scrofa
Elaphurus davidianus
Odocoileus virginianus
Rangifer tarandus
Catagonus wagneri
Hippopotamus amphibius
Balaenoptera acutorostrata
Lipotes vexillifer
Balaenoptera bonaerensis
Kogia breviceps
Platanista gangetica
Eubalaena japonica
Eschrichtius robustus
Neophocaena asiaeorientalis
Inia geoffrensis
Ziphius cavirostris
Phocoena phocoena
Orcinus orca
Tursiops truncatus
Mesoplodon bidens
Delphinapterus leucas
Monodon monoceros
Chiroptera
Myotis myotis
Eptesicus fuscus
Murina feae
Pipistrellus pipistrellus
Myotis davidii
Rousettus aegyptiacus
Myotis lucifugus
Myotis brandtii
Lasiurus borealis
Craseonycteris thonglongyai
Mormoops blainvillei
Megaderma lyra
Miniopterus schreibersii
Anoura caudifer
Carollia perspicillata
Desmodus rotundus
Micronycteris hirsuta
Artibeus jamaicensis
Tonatia saurophila
Eidolon helvum
Miniopterus natalensis
Noctilio leporinus
Hipposideros armiger
Rhinolophus sinicus
Pteronotus parnellii
Hipposideros galeritus
Tadarida brasiliensis
Macroglossus sobrinus
Pteropus alecto
Pteropus vampyrus
Cingulata
Chaetophractus vellerosus
Dasypus novemcinctus
Tolypeutes matacus
Eulipotyphla
Scalopus aquaticus
Solenodon paradoxus
Erinaceus europaeus
Condylura cristata
Sorex araneus
Crocidura indochinensis
Uropsilus gracilis
Hyracoidea
Heterohyrax brucei
Procavia capensis
Lagomorpha
Lepus americanus
Oryctolagus cuniculus
Ochotona princeps
Macroscelidea
Elephantulus edwardii
Perissodactyla
Equus caballus
Equus asinus
Equus przewalskii
Ceratotherium simum cottoni
Dicerorhinus sumatrensis
Diceros bicornis
Ceratotherium simum
Tapirus indicus
Tapirus terrestris
Pholidota
Manis pentadactyla
Manis javanica
Pilosa
Myrmecophaga tridactyla
Tamandua tetradactyla
Choloepus didactylus
Choloepus hoffmanni
Proboscidea
Loxodonta africana
Rodentia
Mus caroli
Mus musculus
Mus pahari
Mus spretus
Ictidomys tridecemlineatus
Marmota marmota
Spermophilus dauricus
Octodon degus
Muscardinus avellanarius
Ctenomys sociabilis
Xerus inauris
Hydrochoerus hydrochaeris
Glis glis
Myocastor coypus
Ctenodactylus gundi
Dipodomys stephensi
Dipodomys ordii
Dasyprocta punctata
Aplodontia rufa
Graphiurus murinus
Allactaga bullata
Cavia aperea
Cavia porcellus
Cavia tschudii
Dolichotis patagonum
Jaculus jaculus
Capromys pilorides
Perognathus longimembris
Cuniculus paca
Acomys cahirinus
Meriones unguiculatus
Psammomys obesus
Rattus norvegicus
Cricetomys gambianus
Dinomys branickii
Castor canadensis
Chinchilla lanigera
Zapus hudsonius
Thryonomys swinderianus
Hystrix cristata
Nannospalax galili
Petromus typicus
Microtus ochrogaster
Fukomys damarensis
Heterocephalus glaber
Ellobius lutescens
Ellobius talpinus
Mesocricetus auratus
Ondatra zibethicus
Onychomys torridus
Peromyscus maniculatus
Sigmodon hispidus
Cricetulus griseus
Sirenia
Trichechus manatus
Tubulidentata
Orycteropus afer
0.0
0.1
0.2
0.3
0.4
Malignancy prevalence (actual for real and imputed, Model 6 prediction for predicted)
real
imputed
predicted

**Supplementary Figure 6. Malignancy prevalence per species, grouped by taxonomic order.** Each point is one of the 194 non-Euarchontan species. Points are black for measured prevalence (real), red for prevalence imputed from a relative in the same genus or family (imputed) and blue for Model 6 predictions (predicted); the x axis shows measured or imputed prevalence for the first two groups and the Model 6 prediction for the third. The dashed line marks zero.

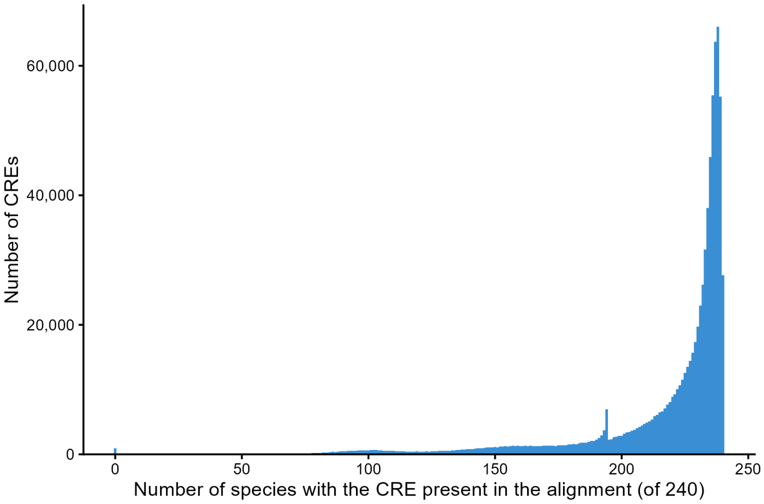


**Supplementary Figure 7. Number of species with a PhyloP score for each CRE.** Histogram of the number of species, out of 240, in which each of the 808,537 CREs has a usable PhyloP score. A CRE was counted as lacking a score in a species when its lnlratio was missing, or was exactly 0 with a p-value of 1 (or -1) and an FDR of 1. Most CREs have a score in more than 200 species.

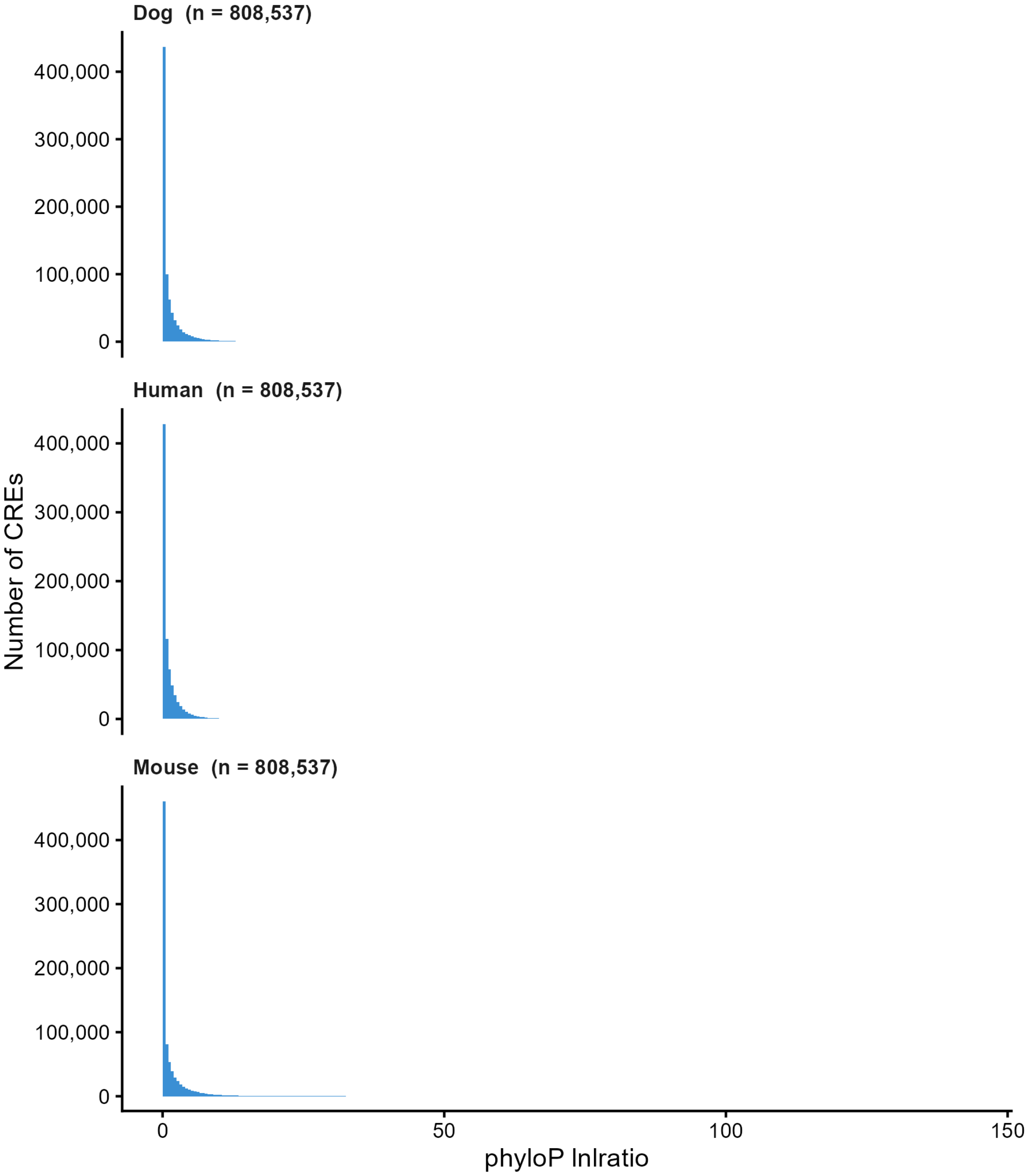


**Supplementary Figure 8. Distribution of PhyloP lnlratio at all CREs in dog, human and mouse.** Histograms (bin width 0.5) of the lnlratio at the 808,537 CREs in dog, human and mouse, with a linear y axis. The x axis extends to 150 because the largest lnlratio values reach 143 in dog and human.

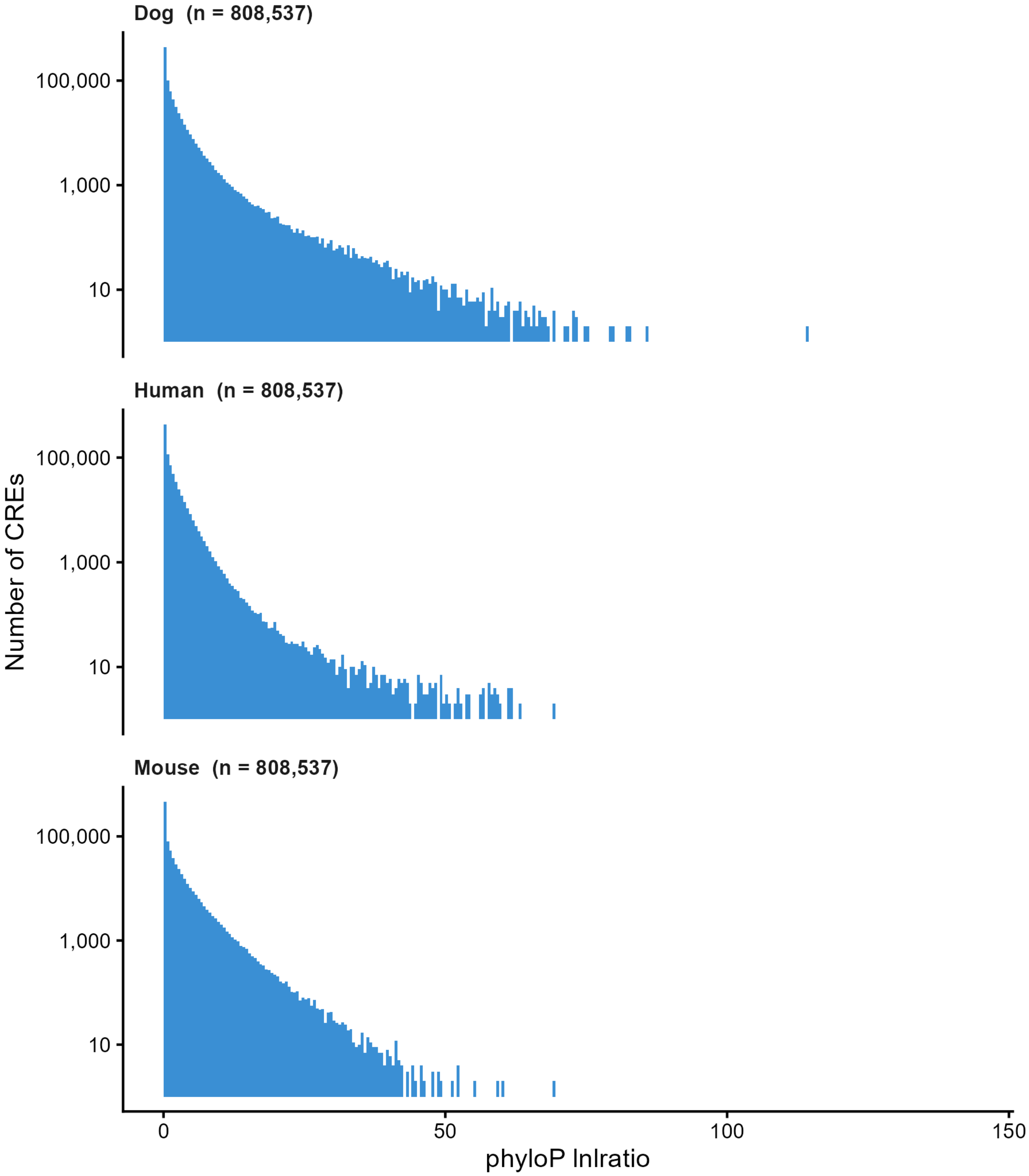


**Supplementary Figure 9.** As Supplementary Figure 8, with a log10 y axis, which shows the tails of the distributions.

### Supplementary tables

**Supplementary Table 1. The 116 regions with nonzero coefficients in Model6.** One row per region: name (ENCODE cis-regulatory element), chromosome and GRCh38 coordinates, nearest gene and its distance, upstream and downstream genes with their distances (negative = upstream), model weight (elastic net coefficient), sign of the weight (60 positive, 56 negative) and the COSMIC Cancer Gene Census gene among the flanking genes, where there is one. Rows are ordered by model weight.

**Supplementary Table 2. PhyloP scores of the 116 Model6 regions in seven species.** For each region (rows ordered by model weight) and each of human, mouse, dog, hippopotamus, hazel dormouse, Ganges river dolphin and giant panda: lnlratio, p-value, FDR (Benjamini-Hochberg, nonParaFDR) and status. Region name, position, genes and model weight are as in Supplementary Table 1.

**Supplementary Table 3. Correlation to human at the 116 Model6 regions for the 194 non-Euarchontan species.** For each species, the correlation with human across the 116 regions (Spearman and Pearson, one row per species and method), the 95% interval from 1,000 resamples of the regions with replacement, the median rank across resamples (1 = most similar to human) and the proportion of resamples in which the species ranked in the top ten.

**Supplementary Table 4. Prevalence comparison between measured, imputed and predicted values.** (A) Number of species, mean, median, standard deviation, minimum, maximum and number of negative values for each group. (B) Pairwise comparisons between the groups: group sizes and means, t-test and Mann-Whitney (Wilcoxon rank-sum) p-values, each with Holm adjustment for the three comparisons.

**Supplementary Table 5. Correlation to human against measured malignancy prevalence, by cancer type.** For each of the 34 COSMIC cancer types, the Spearman correlation (rho) across species between correlation to human at that cancer type's regions and measured malignancy prevalence, using the species with measured prevalence that are not Euarchontan (29 to 30 species per cancer type), with the p-value and the Benjamini-Hochberg adjusted p-value (p_BH). No cancer type is significant after adjustment (lowest p_BH = 0.36).

**Supplementary Table 6. Contribution of individual regions to the Pearson correlation with human.** (A) For dog, hippopotamus and mouse: Pearson correlation of lnlratio with human across the 116 regions, the same after removing human's one, two and three most extreme regions, Spearman correlation, and Pearson correlation on log1p-transformed values. (B) For each of the three species, the five regions with the largest absolute contribution to the Pearson correlation, with their human and species lnlratio, their contribution and their share of the summed absolute contributions.

**Supplementary Table 7. Androgen receptor (AR) expression across species.** (A) Number of tumor samples for each of the 14 groups analyzed (12 non-human species with at least 10 samples, adult human and pediatric human). (B) Number of samples by species and cancer type. (C) All 24 comparisons of each non-human species with adult human and with pediatric human: sample sizes, Wilcoxon rank-sum (Mann-Whitney) statistic, p-value and Benjamini-Hochberg adjusted p-value over the 24 comparisons, with significance symbols as in Figure 4B.

#### Supplementary data

**Data S1. Malignancy prevalence for the 194 non-Euarchontan species.** One row per species: species name, taxonomic order, group (real for measured prevalence, imputed, or predicted by Model 6), malignancy prevalence value, and the position of the species along the tips of the tree in Figure 2. These are the values plotted in Supplementary Figure 6.
